# Allosteric Disruption of DNA-Contacting Loops in CMG Helicase Distinguishes a Potent Inhibitor from a Weaker Analog

**DOI:** 10.64898/2026.12.07.771954

**Authors:** Katarzyna Mizgalska, Marina Gavrilovskaia, Shengyan Xiang, Kendall C. Craig, Mukund Tantak, Timothy H. Tran, Nicholas J. Lawrence, Harshani R. Lawrence, Kwang-Cheng Chen, Mark G. Alexandrow, Wayne C. Guida, Aleksandra Karolak

## Abstract

The CMG (Cdc45–MCM2-7–GINS) helicase is a core component of the DNA replication machinery. Oncogenic signaling, such as MYC or Cyclin E overexpression, or mutant K/H-Ras, increases replication demand and diminishes the number of reserve MCM/CMG complexes. Cancer cells with such depleted reserves contain a CMG/MCM vulnerability that can be exploited with novel CMG/MCM inhibitors as anti-cancer agents. The first reported CMG inhibitors, Coumermycin A1 (CA1) and its smaller derivative Methylbiocin (MBC), inhibit the DNA-unwinding activity of human CMG with IC₅₀ values of ≈15 μM and ≈59 μM, respectively. To investigate the molecular basis of this difference, we performed 500 ns molecular dynamics simulations using completed structures of the 11-protein CMG helicase complex in its apo, ATP-, ADP-, CA1-, and MBC-bound states, with each system totaling ≈1.2 million atoms. Ligand contact analysis identified several functional motifs within the MCM3/7 cleft engaged by CA1 and MBC, with CA1 forming the broadest and most persistent network of contacts. Using dynamic correlation analysis, we traced how this local engagement propagates outward to the DNA-contacting loops that drive helicase motion. We found that the same underlying correlation-loss route linking the cleft to these loops is shared by ADP, CA1, and MBC (in CA1-like pose), but expressed differently depending on distance. The main correlation route to MCM3 and MCM7 DNA-contacting loops is strongly disrupted by ADP, with CA1 and MBC reproducing the same pattern at a smaller scale. Over longer distances, to MCM4 and MCM6 DNA-contacting loops, the main correlation route is already present at a faint, largely contact-independent level in ADP, but is greatly amplified by direct ligand engagement in CA1 and, to a lesser extent, MBC; an amplification that tracks with inhibitory potency. Together, these results define a shared structural and dynamic mechanism of CMG disruption and identify specific cleft regions that may guide the design of more potent inhibitors.

## Introduction

The CMG helicase is the core eukaryotic replicative helicase responsible for DNA unwinding during genome replication. It is a multi-protein complex composed of Cell Division Cycle 45(Cdc45), the heterohexameric Minichromosome Maintenance (MCM2–7) complex, and the heterotetrameric GINS complex (Go-Ichi-Ni-San), consisting of Sld5, Psf1, Psf2, and Psf3 [1]. Assembly of Cdc45 and GINS with MCM2–7 converts the inactive MCM complex into an active, processive helicase that drives DNA replication [2, 3].

During G1, MCM2–7 is loaded at replication origins as an inactive double hexamer. At the onset of S phase, recruitment of Cdc45 and GINS activates two CMG helicases that translocate away from the origin in opposite directions, thereby establishing bidirectional replication forks [4, 5]. The active CMG helicase unwinds parental DNA by translocating 3′→5′ along the leading-strand template, powered by ATP binding and hydrolysis at ATPase sites formed between adjacent MCM subunits [6]. Occupancy of these interfacial clefts by ATP drives conformational changes in the DNA-contacting loops of the central channel, hence propelling the helicase along single-stranded DNA [7, 8].

Unlike many homohexameric helicases, MCM2–7 is heterohexameric, and its six ATPase sites, each formed at the interface between adjacent subunits, combine cis-acting Walker A/Walker B motifs with a trans-acting arginine finger [3, 8], and are not functionally equivalent [4, 8–11]. Mutational studies of *Drosophila melanogaster* CMG show that the six ATPase sites contribute unequally to helicase activity. An arginine-finger substitution in MCM3, which impairs ATP hydrolysis at the MCM3/7 site, abolishes unwinding, whereas a Walker A substitution in MCM7, which impairs ATP binding at the same site, reduces activity to about half of wild type. MCM3 also provides the Walker A motif of the MCM5/3 site, and Walker A substitutions in MCM3 and MCM5 reduce activity to 1–5% of wild type. Substitutions at sites involving MCM2 have intermediate effects, whereas those at the MCM4/6 and MCM7/4 sites have only minor effects [3, 8]. A recent cryo-EM study of CMG stalled at a DNA G-quadruplex proposed a helical inchworm translocation mechanism in which the DNA-binding loops of MCM2 undergo the largest conformational movement of the cycle [12]. In this model, ATP turnover at MCM2/5 mediates the restructuring of the MCM2/5 interface. ATP turnover by MCM3 and MCM7, which follow MCM5 in the ring, is also proposed to drive helicase activity, with the critical ATPase sites clustered on one side of that interface [3, 8, 12]. Together, these studies identify the MCM3/7 interface as one of the functionally critical ATPase sites of CMG.

Further evidence for the substantial importance of the MCM3/7 interface comes from studies on DNA-contacting loops: the pre-sensor-1 (PS1) loop and the helix-2 insert (H2I) loop, which together form the primary DNA-interaction interface within the CMG helicase (**Supplementary Figure 1**). The single-stranded DNA backbone is coordinated by conserved lysine and alanine residues within the PS1 loop, together with conserved serine and valine/isoleucine residues within the H2I loop [12, 13]. Consistent with the essential role of the MCM3/7 interface, systematic PS1-lysine-to-alanine mutagenesis across all six *Saccharomyces cerevisiae* MCM subunits found that only the MCM3 mutation (MCM3-K499A) is lethal, severely reducing DNA unwinding [14]. Structural modeling placed this hairpin at the MCM3/7 interface. This functional distinctiveness makes the MCM3/7 interface an attractive site to study not only for ATP engagement but also for small molecule inhibitor binding. Indeed, the first reported CMG helicase small molecule inhibitors, which are ATP-competitive, can be docked into the MCM3/7 cleft [15] and likely contribute to CMG inhibition by targeting and blocking ATP binding at the MCM3/7 ATPase site, and potentially other sites [15]. For these reasons, in this study we modeled nucleotide and CMG inhibitor binding at the MCM3/7 ATPase cleft.

Given its essential role in DNA replication and cell-cycle progression, the CMG helicase has been investigated in cancer. However, mutations in CMG components are rarely observed as direct drivers of tumorigenesis in human cancers [7]. Under normal conditions, cells maintain a reserve of MCM complexes: a pool of loaded but inactive origins that can be activated when replication is under stress, facilitating fork progression and genome stability. Reducing this reserve impairs the cell’s ability to respond to fork stalling or DNA damage, increasing replication stress and genomic instability, which can lead to cancer development [7]. Oncogenic signaling can further exacerbate this vulnerability: activation of MYC or overexpression of Cyclin E increases origin firing and replication demand, thereby consuming MCM/CMG reserves [16–18], while tumors with TP53 loss or oncogenic KRAS similarly show heightened dependence on the replication machinery [7, 15, 19]. Cancer cells with depleted MCM reserves are therefore particularly sensitive to further loss of CMG function, making CMG inhibition a potential source of synthetic-lethal vulnerability [7]. Recently reported small-molecules Coumermycin A1 (CA1) and its smaller derivative Methylbiocin (MBC) inhibit the DNA-unwinding activity of human CMG with IC₅₀ values of ≈15 μM and ≈59 μM [15]. However, the structural and dynamic basis of their inhibitory activity, including how they may influence the MCM3/7 cleft and the DNA-contacting loops that drive helicase motion, remains largely unknown, limiting rational efforts to design more effective analogs.

To address this gap, we performed 500 ns molecular dynamics simulations of the full 11-protein CMG helicase complex (≈1.2 million atoms) across apo, ATP-, ADP-, CA1-, and MBC-bound systems. Molecular docking into the MCM3/7 cleft helped generate the initial CA1- and MBC-bound configurations. Based on the molecular dynamics trajectory, we characterized ligand stability and binding-site engagement within the MCM3/7 cleft via residue contact frequency and hydrogen-bond occupancy. We assessed how ligand and nucleotide state altered the DNA-contacting loops via residue–DNA contact differences relative to the ATP-bound reference. To mechanistically connect these two regions, we computed dynamic cross-correlation matrices (DCCMs) that capture intermediate- and long-range coupling between the MCM3/7 cleft and DNA-contacting loops. To resolve which cleft–loop correlations were selectively gained or lost upon ligand and nucleotide binding, we performed a pairwise Δ-correlation analysis relative to ATP. We further constructed shortest-path correlation networks to identify the communication route linking the ligand, the MCM3/7 cleft, DNA-contacting loops, and DNA, and tested whether changes in positive coupling were accompanied by an emergent, oppositely phased (anticorrelated) communication network. Together, these analyses reveal shared mechanistic features between CA1 and MBC head-first pose, providing a structural and dynamic basis for future CMG helicase inhibitor design.

## Results

### Molecular docking reveals distinct binding preferences of CA1 and MBC within the MCM3/7 ATPase cleft

A complete and high-resolution protein model is necessary for in-depth computational studies. We completed missing fragments in the cryo-EM CMG structure (PDB ID: 9E2Z, resolution 2.60 Å [12], **Figure 1A)** by chimeric modeling based on 8 homologous templates. The model was deposited in ModelArchive [20] (**Figure 1B**). After model preparation (details in Methods), we performed molecular docking of CA1 and MBC to the MCM3/7 cleft (functional regions of the ATPase cleft are characterized in **Figure 1C**, and ligand molecular structures are shown in **Figure 1D**).

**Figure 1.**
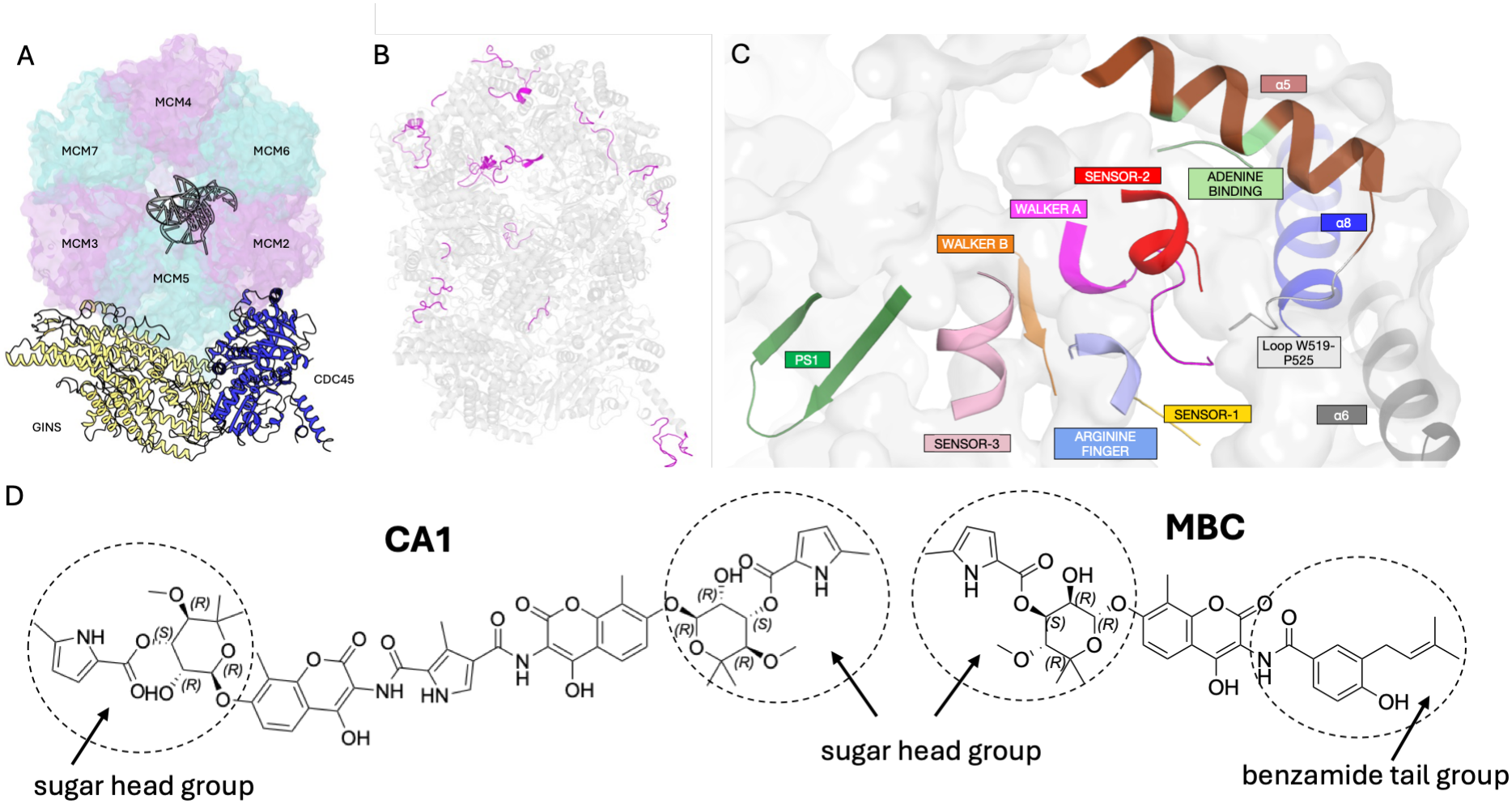
Molecular structures of the CMG helicase complex and compounds. (**A**) CMG helicase (PDB: 9E2Z). (**B**) CMG missing regions (in magenta) completed using homology modeling (details in Methods). (**C**) Functional regions of the MCM3/7 cleft. (D) Coumermycin (CA1) and Methylbiocin (MBC) ligand structures.

The ATP binding mode served as a structural reference for downstream inhibitor docking. ATP was present within the MCM3/7 cleft in the cryo-EM CMG structure we utilized for the computational study, occupying the canonical nucleotide-binding pocket (**Figures 1C and 2A**). The phosphate groups form hydrogen bonds and salt bridges with residues from both subunits, including the MCM3 arginine finger (R478), Sensor-2 (R616), and MCM7 Walker A residues (V385 and K387). The adenosine moiety interacts with Y345 of MCM7.

**Figure 2.**
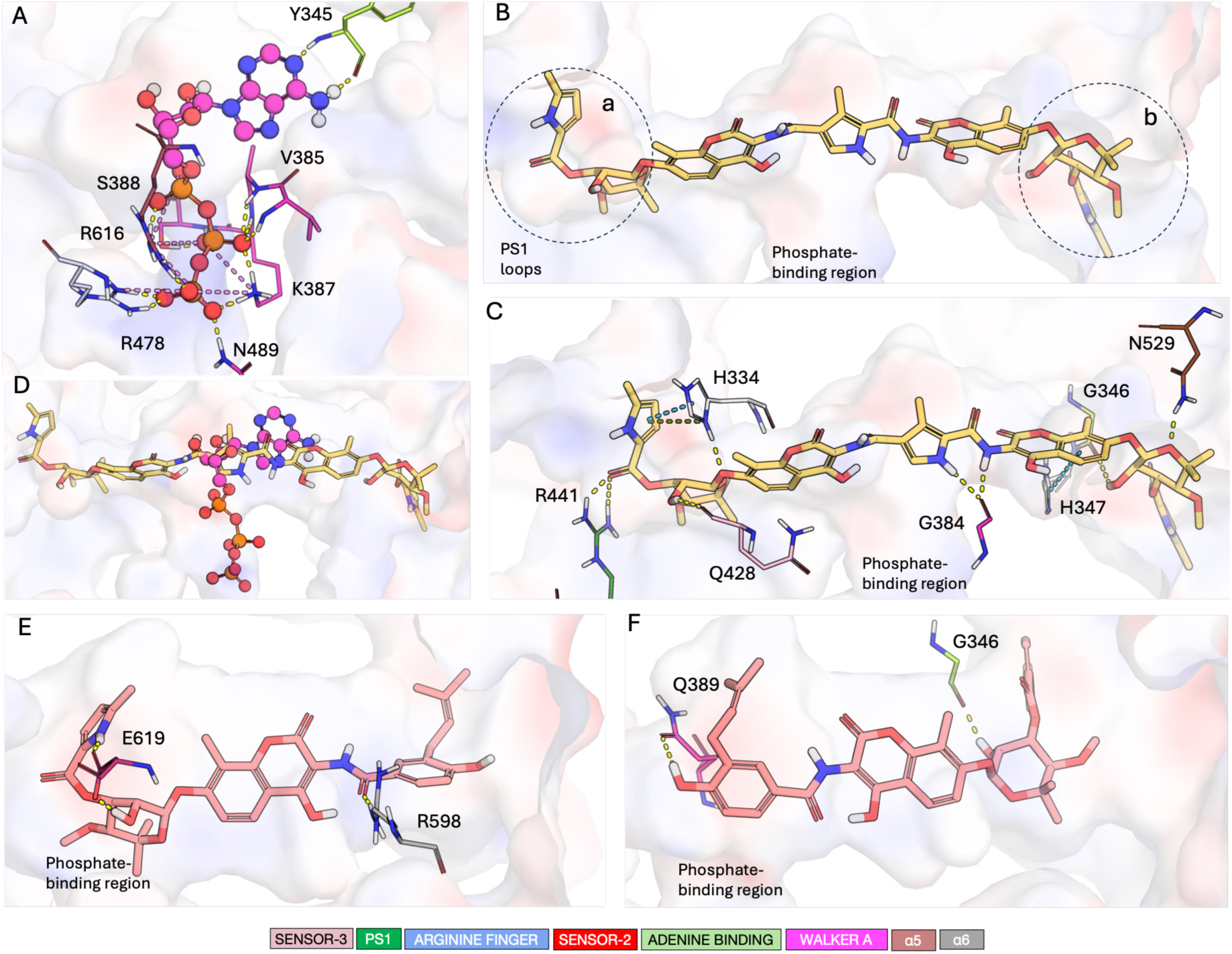
Docking hypothesis of ligand binding to the MCM3/7 cleft. **A**) ATP molecule occupying the canonical nucleotide-binding pocket. (**B**) CA1 conformational variability within the cleft. Two noviose sugar moieties of CA1 are highlighted in circles (a and b). (**C**) The representative pose of the dominant CA1 cluster and its interactions. (**D**) Superposition of CA1 with the ATP molecule. (**E**) CA1-like orientation of MBC (head-first). (F) Tail-first orientation of MBC. Hydrogen bonds in yellow, salt bridge in magenta, π-π interaction in blue, and π-cation interaction in green.

Docking of CA1 revealed substantial conformational variability within the MCM3/7 cleft. Two noviose sugar moieties of CA1 are highlighted in **Figure 2B** (circles a and b). In approximately 67% of the generated poses, CA1 adopted a similar orientation in which the head sugar group extends deeper along the channel towards the PS1 DNA-contacting loop in MCM3 (circle a). In the remaining poses, the head sugar group did not extend as deep, corresponding to a shallower binding mode. Clustering of poses using a 2 Å heavy-atom RMSD threshold revealed several alternative conformations for the sugar tail group, each representing approximately 10–15% of the total poses, indicating considerable flexibility of this region (**Figure 2A**, circle b). Only a small fraction of docking solutions (∼5% of poses) overlapped with the phosphate-binding region of ATP, suggesting that CA1 rarely occupies that region. The representative pose from the dominant cluster (**Figure 2C**) showed a predicted binding free energy of –9.1 kcal/mol. In this conformation, CA1 formed hydrogen bonds with Sensor-3 (Q428), PS1 (R441), Walker A (G384), the adenine-binding region (G346), and α5 (N529), indicating that it interacts with almost the entire MCM3/7 cleft. Superposition of CA1 with the ATP molecule showed steric overlap with the adenosine and ribose moieties of ATP, suggesting potential occupation of central space within the cleft (**Figure 2D**).

Docking of MBC returned multiple binding orientations within the MCM3/7 cleft. Sampling on a 25 Å grid returned predominantly tail-first poses (90%). A smaller, complementary 20 Å grid was used to ensure adequate sampling of the alternative, CA1-like head-first orientation (see Methods). Approximately 17.5% of combined sampling across both grids adopted a CA1-like orientation, in which the noviose sugar head group penetrated deeper into the pocket, while the benzamide tail remained in the MCM7 solvent-exposed region (**Figure 2E**). In this pose, the sugar moiety formed hydrogen bonds with MCM3 Sensor-2 (E619), while the coumarin amide interacted with ɑ6 (R598). A further 27.5% of poses featured the sugar head bent into the phosphate binding region. Many MBC poses (∼55%) adopted a tail-first orientation, in which the benzamide tail occupies the pocket, and the sugar group remains solvent-exposed (**Figure 2F**). This binding mode was associated with a more favorable docking score (–8.20 kcal/mol) compared with the head-first orientation (–6.35 kcal/mol), suggesting that MBC could preferentially bind in an orientation opposite to that observed for CA1, although the binding free energies remained within 2-3 kcal/mol standard error of the method [21]. In the tail-first configuration, interactions involved residues from MCM7, including hydrogen bonds with the adenine-binding region (G346) and Walker A (Q389).

Overall, docking results suggest that CA1 and MBC display distinct binding preferences within the MCM3/7 cleft. CA1 most frequently adopts conformations in which either of the sugar heads extends toward both the MCM7 entrance to the cleft and the PS1 loops. For MBC, the most frequent poses show a tendency for the benzamide tail to bind deeper into the pocket, resulting in a preferred tail-first binding mode. These results indicate that while docking cannot determine the biologically relevant binding conformation and does not fully account for differences in compound activity, it reveals distinct binding preferences of CA1 and MBC, which may contribute to their different inhibitory activities toward the CMG helicase. To further evaluate the stability of the predicted ligand orientations and their interactions with the CMG helicase, representative docking poses were subjected to molecular dynamics simulations.

### Molecular dynamics simulations indicate that CA1 adopts a more stable binding configuration within the MCM3/7 cleft compared to the head-first MBC pose

Before further analysis of the simulation trajectories, we confirmed the structural stability of the CMG complex by calculating the Root Mean Square Deviation (RMSD) of protein backbone atoms relative to the last equilibration frame. Average RMSD ranged from 0.34–0.38 nm across all systems over the 500 ns simulations (**Figure 3A**). The subsequent trajectory analyses were performed on the final 200 ns to ensure fully equilibrated system dynamics.

**Figure 3.**
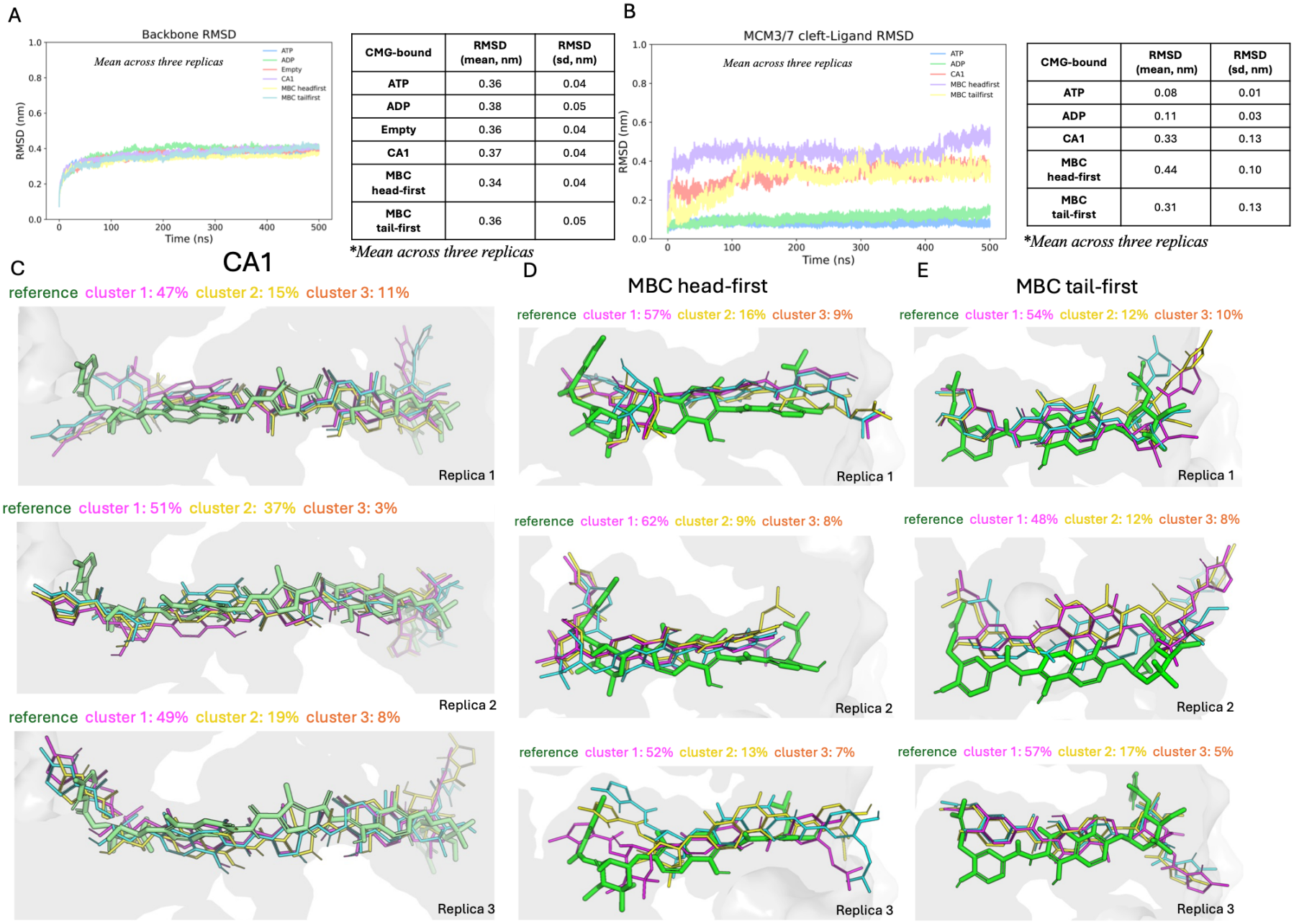
Ligands stability in the MCM3/7 cleft from molecular dynamics simulations. (**A**) RMSD of protein backbone (reference frame: last frame of the equilibration), averaged across three replicas. (**B**) RMSD of ligand heavy atoms with respect to the MCM3/7 cleft backbone (reference frame: last frame of the equilibration), averaged over three replicas. Trajectory frames (300-500 ns) were clustered based on ligand RMSD using the GROMOS method to identify the most populated binding configurations of (**C**) CA1-bound, (**D**) MBC head-first pose bound and (**E**) MBC tail-first pose bound.

Ligand stability was assessed as heavy-atom RMSD relative to the MCM3/7 cleft backbone, with the last equilibration frame as reference. ATP and ADP remained tightly bound throughout the simulations, with mean RMSD values of 0.08–0.11 nm (**Figure 3B**). Inhibitor-bound systems, by contrast, fluctuated during the first ∼100 ns before settling into stable configurations, indicating that the initial docking poses underwent rearrangement before reaching a stable bound state. To identify the dominant bound conformation for each inhibitor, we clustered trajectory frames from 300 to 500 ns by ligand heavy-atom RMSD (**Figure 3**).

CA1’s flexibility during the simulation concentrated on its solvent-exposed sugar moieties, particularly the one near the MCM7 exit. Despite this intermediate flexibility, the dominant clustered conformation stayed close to the initial (“reference”) docking pose, with an average RMSD of 0.33 nm (**Figure 3B-C**). Of the two MBC poses, the head-first pose was less stable: it showed the largest overall displacement during the production run (average RMSD 0.44 nm), with increased mobility in the coumarin core, the sugar head, and the benzamide tail (**Figure 3B, D**). The tail-first pose was comparatively more stable with average RMSD = 0.31 nm (**Figure 3B, E**).

### CA1 establishes a broader interaction network within the MCM3/7 cleft than the MBC head-first pose, including persistent contacts with functionally important motifs

Residue contact frequencies (**Figure 4A**) and hydrogen bond occupancies (**Figure 4B**) were used to characterize ligand binding within the MCM3/7 cleft across all simulated systems. ATP and ADP showed largely similar interaction profiles, both maintaining frequent contacts with the arginine finger, Sensor-2, the adenine-binding region, Walker A, and α5. ADP, however, showed a marked loss of interactions with Walker B and Sensor-1, with contact frequencies dropping to near zero compared to average occupancies of 67% and 48%, respectively, in the ATP-bound system.

**Figure 4.**
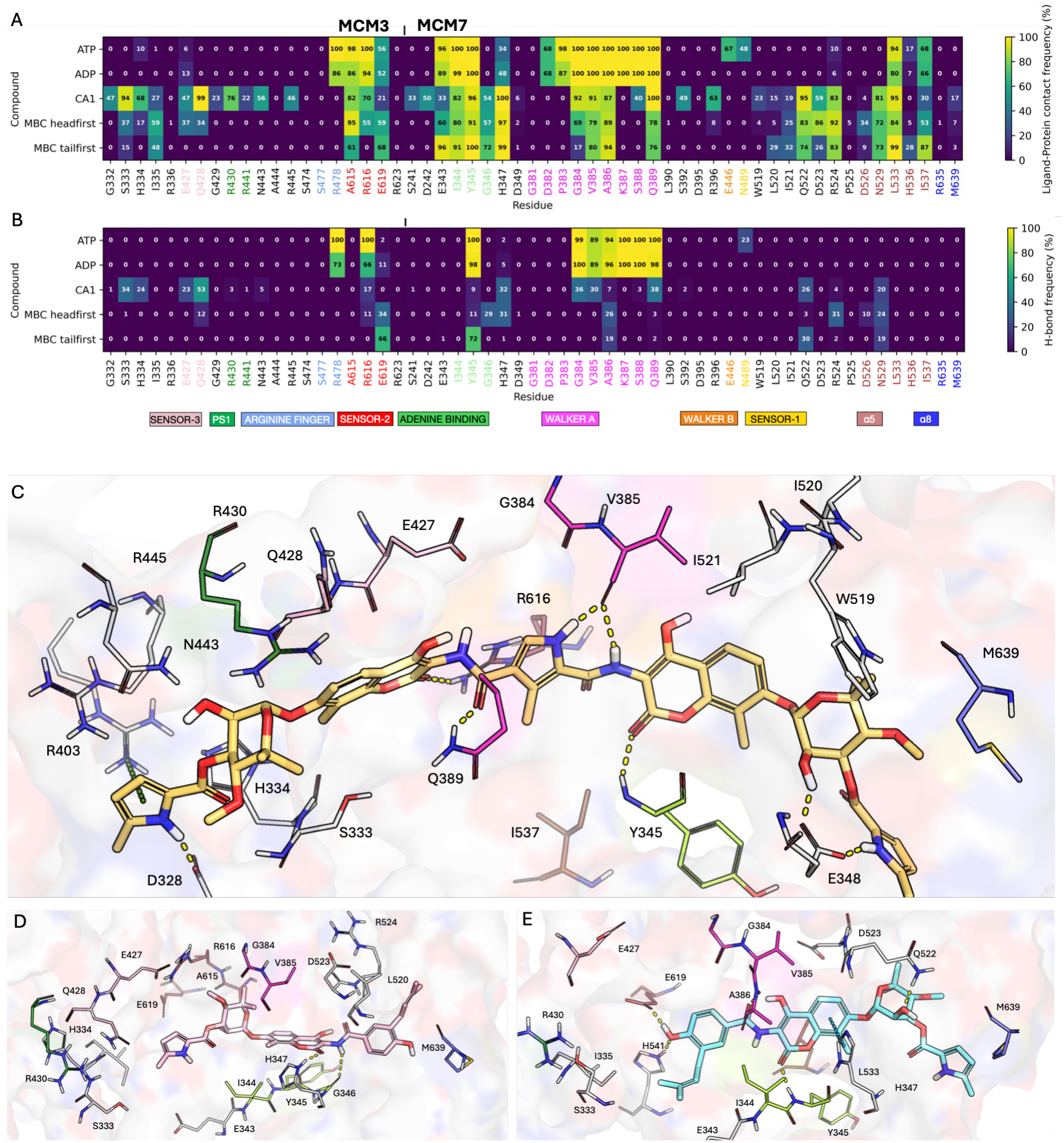
Ligand-MCM3/7 cleft contacts. (**A**) Ligand-MCM3/7 cleft contact frequency (%), averaged across three replicas. (**B**) Hydrogen bond frequency (%), averaged across three replicas. Interactions visualization of the most frequent conformation across three replicas of (**C**) CA1, (**D**) MBC head-first, and (**E**) MBC tail-first.

Among the inhibitors, CA1 established the broadest interaction network in the cleft, with persistent contacts at Walker A, Sensor-2, the adenine-binding region, and MCM7 regions W519–P525, α5 and α8. CA1 also formed the most extensive hydrogen-bond network and was the only ligand contacting the PS1-associated region and residues N443 and R445, and it showed the highest interaction frequency with Sensor-3. The MBC head-first pose showed a narrower profile by comparison: contacts with Sensor-2, Sensor-3, the adenine-binding region, and MCM7 regions W519–P525 and α5 were retained, but Walker A engagement was reduced relative to CA1 (hydrogen bonds to three Walker A residues for CA1 vs. one for MBC head-first). The MBC tail-first pose, in contrast to both the CA1 and MBC head-first poses, lacked Sensor-3 contacts and exhibited the lowest Walker A hydrogen-bond frequency. However, all three inhibitor-bound systems shared substantial contact occupancy at the solvent-exposed MCM7 region (W519–P525) and α5. Comparing the dominant conformational clusters from the simulations to the initial docking poses, CA1 largely preserved its docked interaction pattern, retaining contacts with the same cleft regions throughout the simulation **(Figure 4C)**. The MBC head-first pose underwent partial rearrangement: Sensor-2 contacts remained stable, but the dominant polar interactions stabilized in the adenine-binding region **(Figure 4D)**. For MBC tail-first, the polar interactions with the adenine-binding region were preserved, but the dominant hydrogen-bonding partner shifted from Walker A to Sensor-2 **(Figure 4E)**.

### ATP supports a coordinated PS1/H2I DNA-contact network that is redistributed in apo and inhibitor-bound states

We calculated pairwise residue–DNA contact differences over the final 200 ns of the simulations, relative to the ATP-bound CMG helicase, retaining only consistent changes across replicas of the same system (see Methods for details). This analysis revealed system-dependent rearrangements of DNA contacts, particularly within the PS1 and H2I DNA-contacting loops (**Figure 5A**).

**Figure 5.**
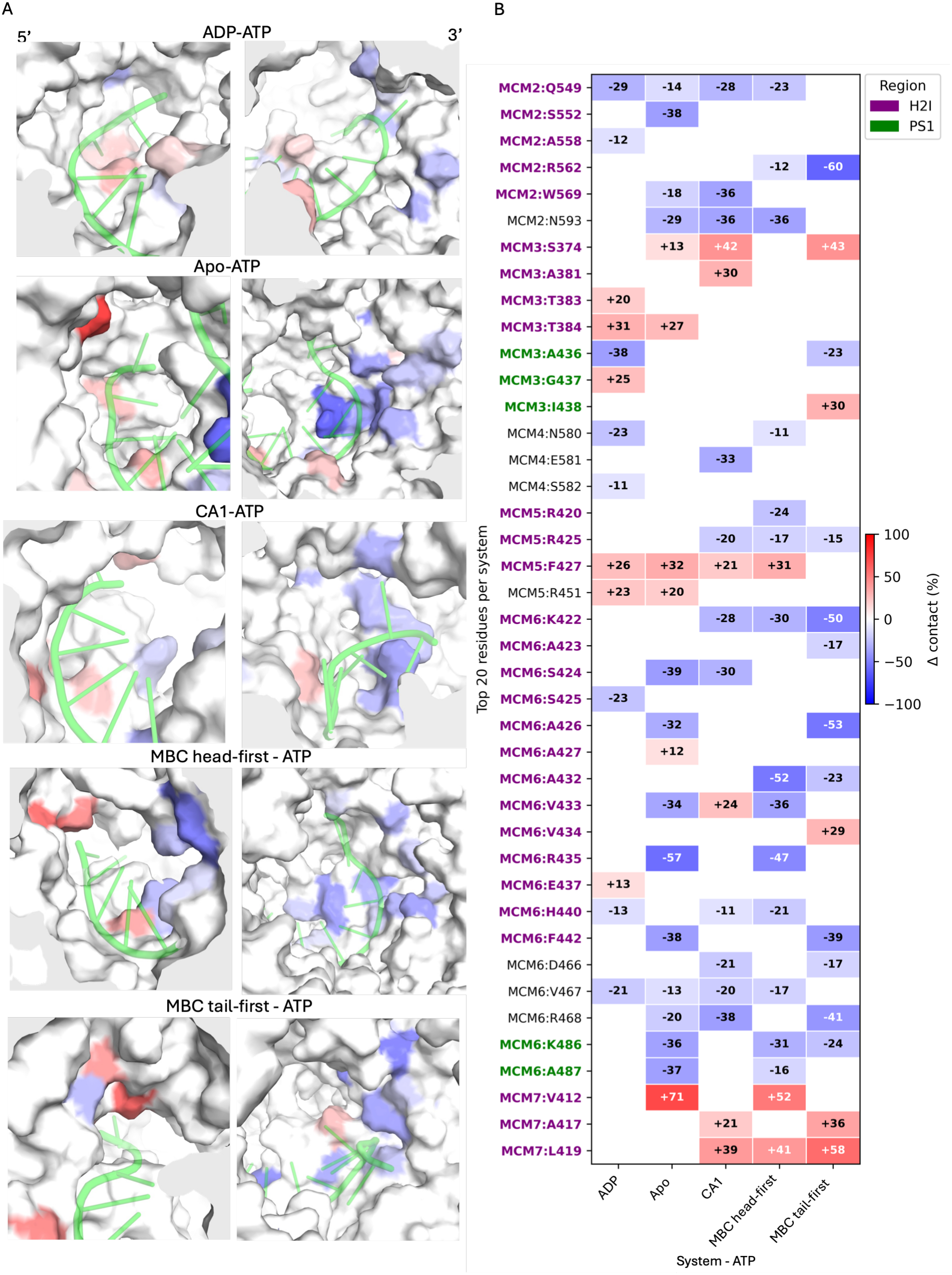
Pairwise contacts analysis of DNA contacts. **(A**) Structural visualization of mean pairwise Δ contact change between each system and ATP (replica-level analysis). Increases are shown in red and decreases in blue, according to the change magnitude (negligible mean differences of ≤ 0.1 are not shown). (**B**) The top 20 residue contact changes per system were combined into a heatmap, with residues annotated by their location in the H2I or PS1 structural elements.

Several positively charged residues showed reduced DNA contacts in apo and inhibitor-bound systems. K486 (PS1, MCM6) contacts to DNA decreased by 36% in the apo and 24-31% in MBC-bound systems relative to ATP (**Figure 5B**). MCM6 K422 (H2I) showed no change in ADP contact but decreased by 28%, 30%, and 50% in the CA1, MBC head-first, and MBC tail-first systems, respectively. MCM6 R468 similarly showed no reduction in ADP but decreased by 20%, 38%, and 41% in the apo, CA1, and MBC tail-first systems, respectively. Together, these reductions indicated weakening of the charged DNA-binding interactions across non-ATP states. A CA1-specific decrease was also observed for MCM4 E581.

H2I residues showed evidence of contact redistribution rather than uniform loss. The MCM2 S552 and MCM6 S425 showed reduced contacts in ADP and apo systems, while MCM3 T383 and T384 showed increased contacts in the same systems, consistent with a local rearrangement of the H2I–DNA interface. Inhibitor-specific differences were also apparent: CA1 increased contacts for MCM3 A381 (+30%) and MCM6 V433 (+24%), whereas MBC-bound systems decreased contacts for MCM6 A432 and V433 by up to 52%, reflecting divergent structural effects on the H2I.

Hydrophobic and aromatic residues demonstrated variable changes in contacts. V467 (MCM6) contacts with DNA decreased in nearly all systems, while CA1 showed an additional 36% decrease in contacts for residue W569 (MCM2). Conversely, increased contacts were observed for MCM3 S374, MCM5 F427, and the MCM7 H2I hydrophobic patch (V412, A417, L419), predominantly toward the 5′ DNA region (entering the central channel).

In the overall spatial pattern, the ADP-bound system showed a fragmented distribution of contact changes with scattered decreases at the 3′ end. Apo and inhibitor-bound systems displayed more organized rearrangements: clustered decreases at the 3′ end accompanied by increased contacts toward the 5′ end, qualitatively similar to ADP but more pronounced and spatially coherent. This asymmetric redistribution suggests altered translocation directionality, in which loss of 3′ contacts may weaken the translocation grip, while increased 5′ contacts may reflect transient anchoring. Together, these findings indicate that ATP supports a coordinated PS1/H2I DNA-contact network that is systematically redistributed upon nucleotide loss or inhibitor binding.

### Ligand- and nucleotide-bound states modulate long-range coupling across the CMG helicase

We computed dynamic cross-correlation matrices (DCCM) to characterize intermediate- and long-range communication between the MCM3/7 cleft and DNA-contacting loops across all systems. DCCMs report the pairwise correlation in motion between two atoms, ranging from −1 (anti- or negatively correlated) to +1 (positively correlated) (**Figure 6A-F**, left panels) To translate a DCCM into a structural view, each MCM3/7 cleft residue, DNA-contacting loop residue, DNA residue, and a ligand heavy atom was assigned a single representative value summarizing its net coupling tendency toward a long-range communication partner group (MCM3/7 cleft residues were evaluated against DNA-contacting loops and vice versa; ligand atoms against DNA-contacting loops; DNA against MCM3/7 cleft residues). For each residue or atom, correlations to all members of its partner group were summed separately by sign, and the sign with the greater cumulative strength was taken as that residue’s dominant coupling tendency. The assigned magnitude (color mapping) corresponds to the single strongest correlation of that dominant sign. This mapping is shown as a structural overlay alongside each DCCM heatmap (**Figure 6A-F**, right panels), giving a simplified summary of the long-range coupling.

**Figure 6.**
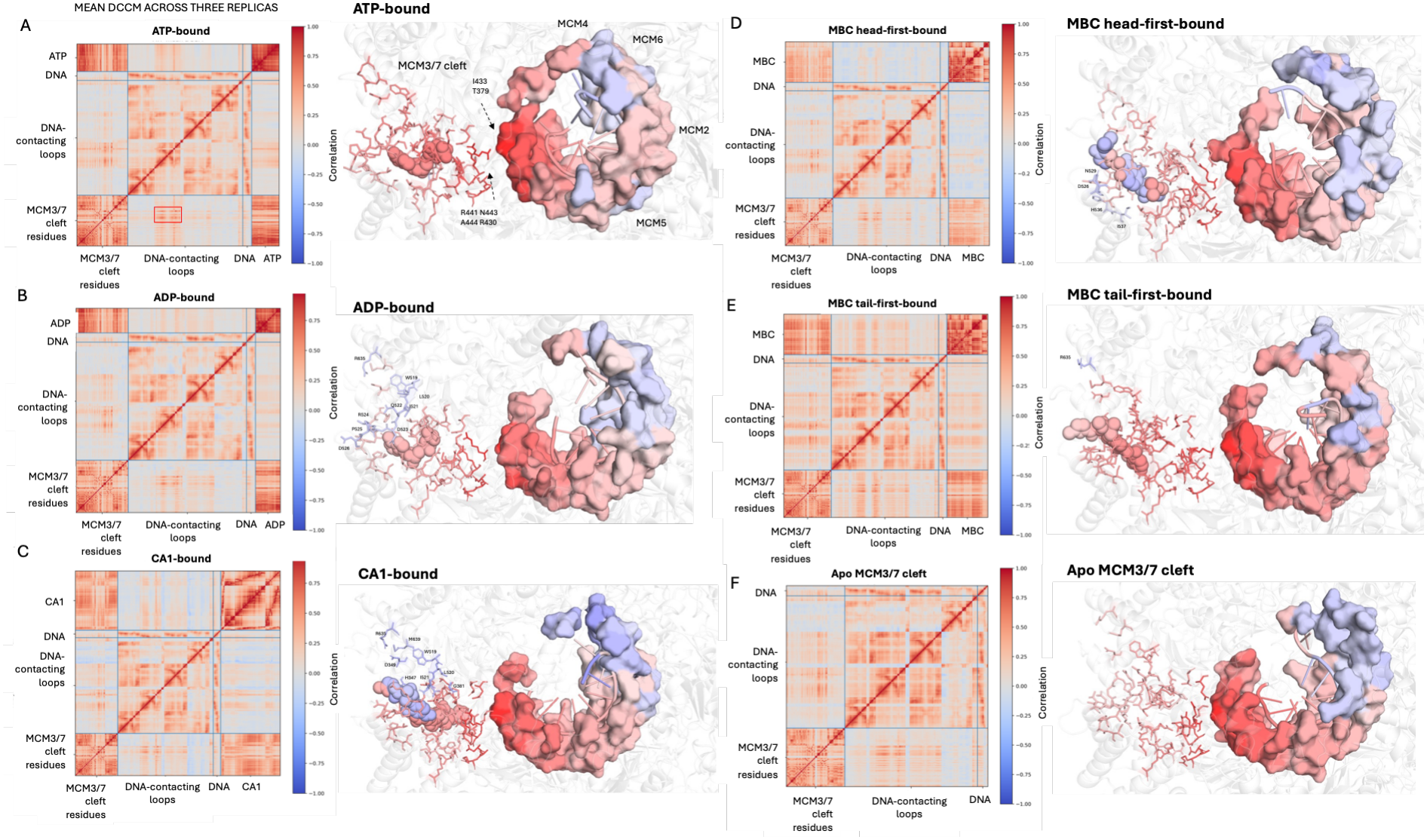
Correlated motions of the CMG helicase subunits. (**A**)-(**F**) Panels representing each system: ATP-bound, ADP-bound, CA1-bound, MBC head-first-bound, MBC tail-first-bound, and apo cleft. Within each panel - **Left**: mean dynamic cross-correlation matrix (DCCM) of MCM3/7 cleft, ligand, DNA-contacting loops, and DNA across three replicas of each system. DCCMs report the pairwise correlation in motion between two atoms, ranging from −1 (anticorrelated) to +1 (correlated). **Right**: Structural view of the pairwise correlations where each MCM3/7 cleft, DNA-contacting loop, DNA, and ligand residues are colored by overall long-range coupling behavior (MCM3/7 cleft against DNA-contacting loops; DNA-contacting loops against MCM3/7 cleft; ligand atoms against DNA-contacting loops; DNA against MCM3/7 cleft).

Across all systems, strongest positive correlations were consistently observed at the intermediate distance (∼10 Å) between residues in the MCM3/7 cleft and MCM3 DNA-contacting regions, primarily involving PS1 loops and their immediate neighbors. Residue pairs such as R441–I433, R430–I433, N443–I433, and A444–T379 repeatedly appeared among the highest-correlation pairs (0.55–0.72), reflecting their close spatial proximity and coordinated motion (**Supplementary Figure 2** and **Figure 6A**, red rectangle and labeled residue positions). The substantial overlap in top-ranking pairs across systems indicates a conserved dynamic network. Critically, these correlations are preserved in the apo system, confirming that this intermediate coupling reflects intrinsic dynamics of the MCM3 rather than a ligand-induced effect.

There are differences in the net coupling correlation sign between the MCM3/7 cleft and DNA-contacting residues across systems. In the ATP-bound state, nearly all cleft residues display positive-dominated coupling, producing a uniformly positive pattern (**Figure 6A**). ADP- and inhibitor-bound systems experience weakening and emergence of weakly negative correlations, which frequently reverse the dominant correlation sign of individual residues, particularly in the solvent-exposed region of MCM7. ADP system features noticeable blue solvent-exposed regions W519-D526 and R635 (labeled in **Figure 6B**), though the nucleotide atoms themselves retain positive-dominated correlations. In the CA1-bound system, similar residues are affected, with the effect extending to ligand atoms as well: the coumarin ring and sugar head group display near-zero or weakly negative (anti-) correlations with DNA-contacting loops (**Figure 6C**), indicating a disruption of coordinated motion. A similar pattern is observed in the MBC head-first system, involving residues D526, N529, H536, and I537 and most ligand atoms (**Figure 6D**). Notably, correlation sign reversals are not confined to the cleft residues: MCM4 and MCM6 DNA-contacting loop residues located ∼40–50 Å from the MCM3/7 cleft also shift from positive-dominated to negative-dominated coupling relative to the ATP state, indicating that ligand-induced dynamic perturbations propagate across the full helicase ring.

### Conserved underlying correlation loss is shared by ADP, CA1, and MBC (in CA1-like pose) but magnified differently depending on distance

To identify the specific residue pairs that alter communication pathways, we performed a pairwise Δ-correlation analysis relative to ATP, restricted to residue pairs in which one residue is in the MCM3/7 cleft, and the other is in a DNA-contacting loop. For each such pair, we compared the mean correlation in the ATP-bound reference with its mean value in other system. Pairs differing by at least 0.2 were classified as a gain or a loss of correlation relative to ATP. This provided a higher-resolution view of network rewiring than the global DCCM comparison. Residues in affected pairs are shown as sticks on the structure (**Figures 7 and 8**), colored blue for a loss and red for a gain of correlation, with color intensity scaled to the magnitude of the largest change involving that residue. Separately, we highlight the individual residues most frequently involved across pairs of changes, since these represent hubs disproportionately responsible for network rewiring in each system.

**Figure 7.**
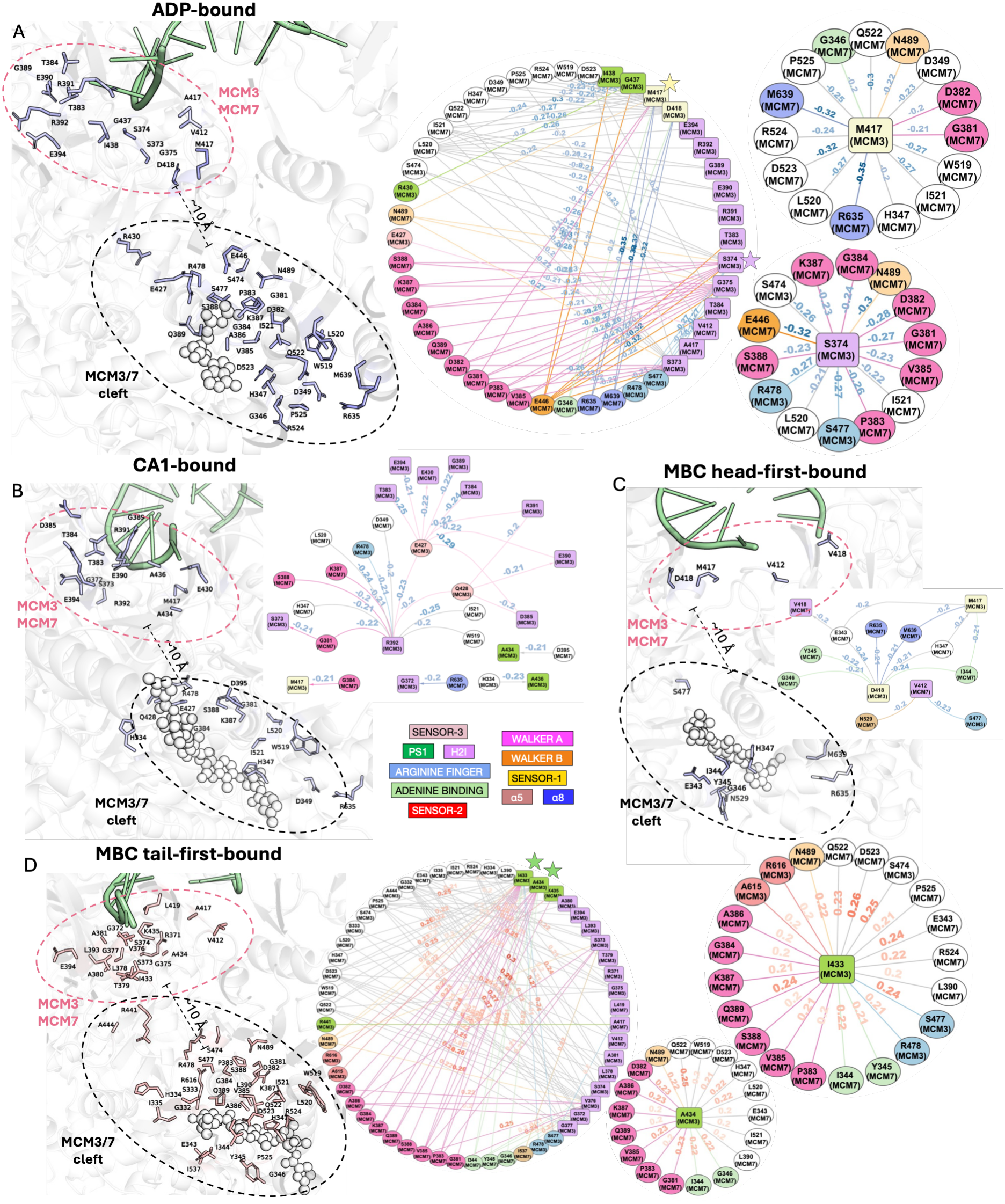
Intermediate pairwise correlation changes relative to ATP. (**A**) ADP-bound, (**B**) CA1-bound, (**C**) MBC head-first-bound and (**D**) MBC tail-first-bound systems. **Left panels**: Affected residues are shown as sticks on the structure, colored blue for a loss of correlation and red for a gain of correlation, with color intensity scaled to the magnitude of the largest change for that residue. **Right panels**: Bipartite networks with MCM3/7 residues (circular nodes) and DNA-contacting loop residues (square nodes) signed by Δ. Hub residues marked with a star shape are shown in a separate subnetwork.

**Figure 8.**
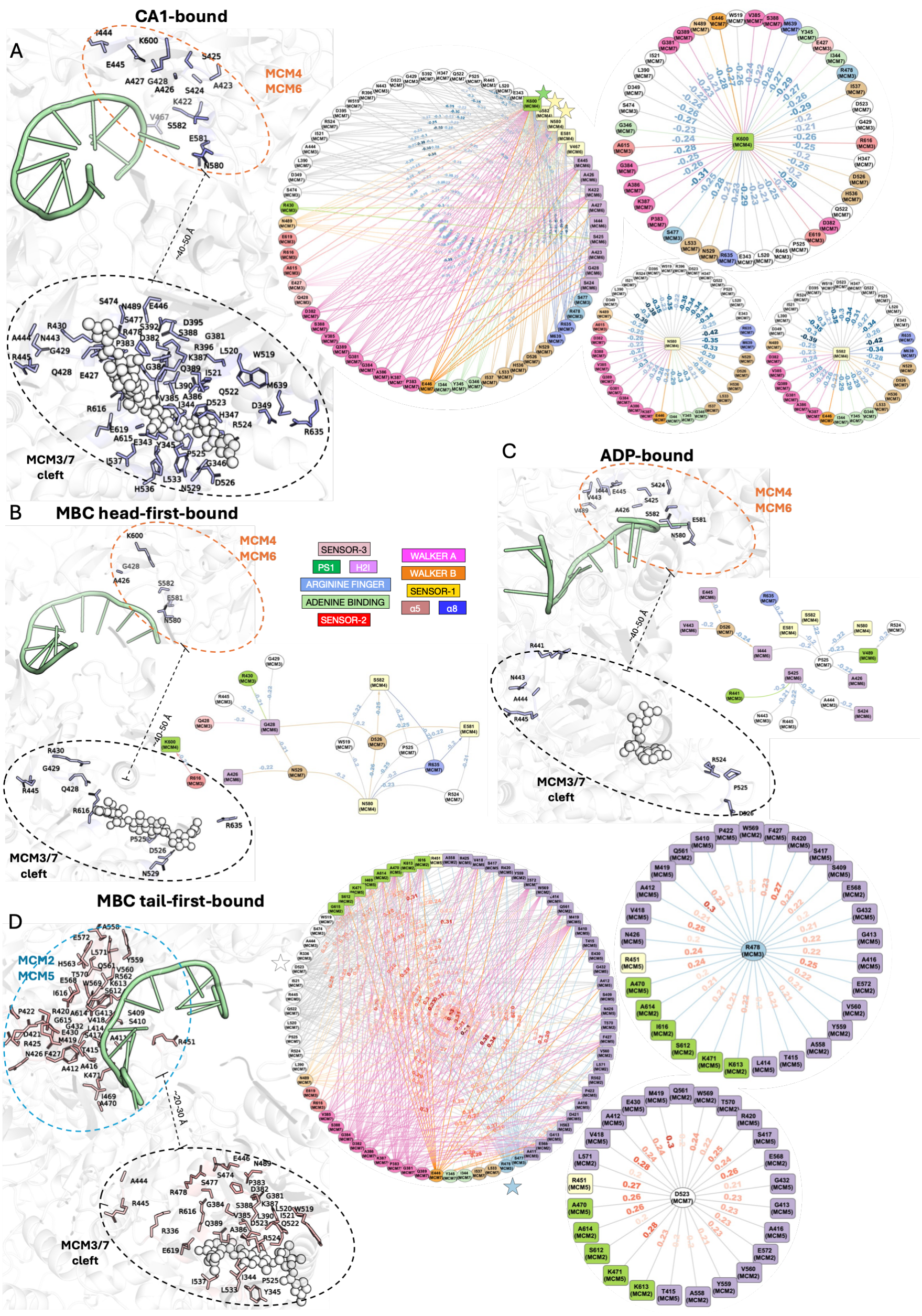
Long-range pairwise correlation changes relative to ATP. (**A**) ADP-bound, (**B**) CA1-bound, (**C**) MBC head-first-bound and (**D**) MBC tail-first-bound systems. **Left panels**: Affected residues are shown as sticks on the structure, colored blue for a loss of correlation and red for a gain of correlation, with color intensity scaled to the magnitude of the largest change for that residue. **Right panels**: Bipartite networks with MCM3/7 residues (circular nodes) and DNA-contacting loop residues (square nodes) signed by Δ. Hub residues marked with a star shape are shown in a separate subnetwork.

### Intermediate pairwise correlations change relative to ATP

Intermediate correlations represent a coupling between the MCM3/7 cleft and the DNA-contacting loops of MCM3 and MCM7, which are located ∼10 Å apart. ADP, CA1, and MBC head-first all showed intermediate correlation loss, with ADP being the most extensive (85 cleft–loop pairs decreased by more than 0.2 relative to ATP), followed by CA1 (27 pairs) and MBC head-first (14 pairs). Maximum magnitude followed the same order: up to −0.35 in ADP, −0.29 in CA1, and −0.24 in MBC head-first (**Figure 7**).

The correlation loss between the MCM3/7 cleft and the MCM3 and MCM7 DNA-contacting loops in the ADP-bound system engages multiple functional regions of the cleft, most prominently the solvent-exposed region (W519-P525, up to 10 pairs) and Walker B (E446, 7 pairs), followed by Sensor-1 (N489, 4 pairs), Walker A (D382, 4 pairs), arginine finger (S477, 3 pairs), and α8 (R635, 3 pairs), with minor involvement of Sensor-3, adenine-binding region, and PS1 (**Figure 7A**).

CA1- and MBC head-first bound systems share correlation loss regions with ADP, as common core of intermediate perturbation. Shared regions include the solvent-exposed region, arginine finger, and α8 on the cleft side, though to a much lesser extent compared to ADP-bound (only 2– 3 pairs per residue vs. 10 pairs in ADP) (**Figure 7A vs. 7B and 7C**). ADP- and CA1-bound also share correlation loss in Walker A, Sensor-3, and PS1, suggesting that CA1 more closely mimics ADP baseline perturbation than MBC. In the CA1-bound system, Sensor-3 (E427, 9 pairs) dominates as the primary intermediate hub, losing correlation to multiple MCM3 loop residues. On the loop side, the H2I residues are most affected across systems, particularly the S373–G375 region in MCM3 and the M417–D418 region in MCM7, with the single largest decrease at the R635–M417 pair in ADP (Δ = −0.35).

MBC tail-first shows the opposite pattern: 45 pairs are weakened between MCM3/7 cleft and intermediate DNA-contacting loops, while more than twice as many (106 pairs) show increased correlation (**Figure 7D**). The main cleft-side contributors to this gain are Walker A (A386, 5 pairs), the solvent-exposed region (Q522-P525, up to 9 pairs), and the adenine-binding region (I344, 4 pairs), coupled mainly to the PS1 residues (I433-A434, 18-21 pairs), and the H2I (V376, 17 pairs). Interestingly, correlation pairs involving residue I433 were among the strongest across all five systems (**Supplementary Figure 2**), and their further strengthening in this pose may suggest increased intermediate coordination.

### Long-range pairwise correlations change relative to ATP

Long-range correlations indicate a coupling between the MCM3/7 cleft and the MCM4 and MCM6 DNA-contacting loops, which are spatially separated by ∼40 Å. ADP, CA1, and MBC head-first all show long-range correlation loss, though to markedly different extents: CA1 being the most extensive, with 218 pairs decreasing by more than 0.2 relative to ATP, followed by MBC head-first (22 pairs) and ADP (16 pairs). Maximum magnitude follows the same order: up to Δ = −0.42 in CA1, −0.26 in MBC head-first, and −0.24 in ADP.

CA1-bound long-range correlation loss to MCM4 and MCM6 DNA-contacting loops spans almost the entire MCM3/7 cleft: Sensor-1 (N489, 10 pairs), Sensor-3 (E427, 9 pairs), Walker A (D382, 8 pairs; K387, 7 pairs), Walker B (E446, 9 pairs), α8 (R635, 9 pairs) and solvent-exposed region (W519–P525, D349, up to 7 pairs), with lesser contributions from α5, PS1, Sensor-2, the arginine finger, and the adenine-binding region (2–6 pairs each; **Figure 8A**). Main MCM4 and MCM6 hubs of correlation loss are: K600 (40 pairs), N580-S582 (27-34 pairs), K422 (21 pairs), E445 (18 pairs), A423 (15 pairs) and S425 (10 pairs), reinforcing a broad weakening of electrostatic coupling to DNA. The most pronounced individual decreases affect R635–N580 and R635–S582 pairs (both Δ =−0.42).

An underlying shared correlation-loss core exists in the same regions of three systems: CA1-, MBC-head-first, and ADP-bound. It involves pairs between the solvent-exposed/α8 region and the N580–S582 region of MCM4, and between the PS1 part of the MCM3/7 cleft and the S425–G428 region of MCM6. The extent of shared effects within these three systems differs sharply: up to 34 pairs in CA1, 6 in MBC head-first, and 4 in ADP (**Figures 8A–C**). CA1 and MBC head-first also show loss of correlation between Sensor-2 and K600 (MCM4) and Sensor-3-G428 (MCM6), suggesting specific inhibitor-induced effects.

In contrast, MBC tail-first shows a substantial increase in correlation with a different pair of DNA-contacting loops, MCM2 and MCM5, with 322 pairs increasing by more than 0.2 relative to ATP (**Figure 8D**). These gains focus mainly on the arginine finger (R478, 29 pairs), Walker A (D382, 25 pairs), and the solvent-exposed region (D523, 25 pairs). On the DNA loops side, the strengthened correlations are centered on M419, A470-E572 (19-22 pairs). Notably, this same solvent-exposed cleft region showed decreased correlation in CA1 and MBC head-first, suggesting an opposite effect depending on ligand pose, similar to that observed in the previously described intermediate section. A further set of 29 gain pairs involves MCM6, centered on V467, D466, and R468 (7–12 pairs each), but MCM4 contributes no gain pairs in this region. This does not mirror CA1, whose MCM6 losses instead concentrate on a distinct residue set (K422-S425, E445), indicating that they perturb largely non-overlapping parts of MCM6. Notably, D466 and R468 were previously found to lose direct DNA contact in the MBC tail-first system; their increased dynamic correlation with the cleft observed here suggests that reduced DNA engagement is accompanied by tighter dynamic coupling to the cleft, rather than a general loss of coordination.

Together, these results show that ADP and inhibitor binding share core regions of correlation loss, although the extent depends on distance (intermediate vs. long-range DNA-contacting loops) and ligand pose (MBC head-first vs. tail-first). ADP predominantly weakens intermediate coupling within the MCM3/7 cleft and MCM3 and MCM7 DNA-contacting loops, with a modest long-range loss to MCM4 and MCM6 DNA-contacting loops. CA1 partially mimics an ADP-like intermediate disruption pattern, but most CA1-bound correlation-loss regions lie in distal DNA-contacting loops, MCM4 and MCM6. MBC head-first’s intermediate- to long-range effect is comparable, with a slightly higher long-range component. Across these three systems, most weakened pairs between MCM3/7 cleft and all DNA-contacting loops reflect a reversal in coupling sign: from positive correlation in ATP to negative correlation in the comparison system, and this proportion scales with the total extent of weakening: 52% in ADP (54 of 103 pairs), 59% in MBC head-first (24 of 41 pairs), and 84% in CA1 (208 of 248 pairs), indicating that CA1 does not merely weaken MCM3/7 cleft–DNA-contacting loops coupling but frequently drives it into anticorrelation. Correlation gains were negligible by comparison to losses in ADP-, CA1-, and MBC head-first bound systems, at almost an order of magnitude fewer increase pairs than losses (17 in ADP, 11 in MBC head-first, and 9 in CA1, which is almost a 28-fold difference relative to CA1’s 248 weakened pairs). MBC tail-first departs from this pattern: rather than weakening communication, it produces widespread gains in correlation across both intermediate- and long-range regions (MCM2 and MCM5 DNA-contacting loops), centered on the arginine finger, Walker A, and the solvent-exposed cleft region. Notably, the same solvent-exposed region drives correlation loss in ADP, CA1, and MBC head-first, but correlation gain in MBC tail-first, indicating a direct pose-dependent reversal at the same structural location. The tail-first pose is also inconsistent with the reported structure-activity relationships of aminocoumarin CMG inhibitors [15], where potency follows the head group: CA1, which has two sugar head groups, is the most potent, MBC, which has one, is less potent, and novobiocin, whose head-group region is altered, shows almost no inhibitory capacity. MBC and novobiocin share the same tail, so the difference in their potency cannot be attributed to this part of the molecule. CA1 has the sugar head group at each end and no tail, so any CA1 binding mode places a head group in the pocket. The MBC head-first pose reproduces this arrangement, whereas the tail-first pose does not. Together with the structure-activity trend above, this favors the head-first orientation as the more likely binding mode for MBC.

### Inhibitor binding disrupts the ATP-to-DNA communication network

The pairwise analysis shows which individual MCM3/7 cleft–DNA loops pairs change relative to ATP, but not whether the ligand is connected to DNA through a continuous route of coupled motion. To test this, we built a correlation network for each system separately, using ligand atoms, MCM3/7 cleft residues, DNA-contacting loop residues, and DNA as nodes, and linking nodes whose motions were strongly correlated (r ≥ 0.4). We then identified the strongest connecting path from the ligand to DNA in each system and compared these paths across systems (Table 1). In ATP and ADP, the ligand reaches DNA via a shared route through Sensor-3 residue E427 and the DNA-contacting loop residue L378 (MCM3), with ADP showing a slightly higher path cost. Network graphs for each system are provided in **Supplementary Figure S3**. As an example, in **Supplementary Figure 3A** nodes represent ligand heavy atoms, protein residues (Cα atoms), and DNA nucleotides (phosphate atoms). The ATP-bound path highlighted in red runs from the β-phosphate oxygen O3β of ATP through MCM3 residues E427 and L378 to the phosphate of deoxyadenosine 56 (DA56) in the DNA. CA1 and MBC head-first-bound systems reroute this pathway through different cleft residues (PS1 residue R430 for CA1; and a two-arginine relay: R336 and R445, for MBC head-first) and engage a different DNA base (DG55 instead of DA56). MBC head-first shows higher path cost and fragmentation than CA1 (10 vs. 4 connected components). MBC tail-first stands apart structurally: its path bypasses the DNA-contacting loops entirely (ligand → N443 → DA56), the only system with this direct, three-component route.

**Table 1.**
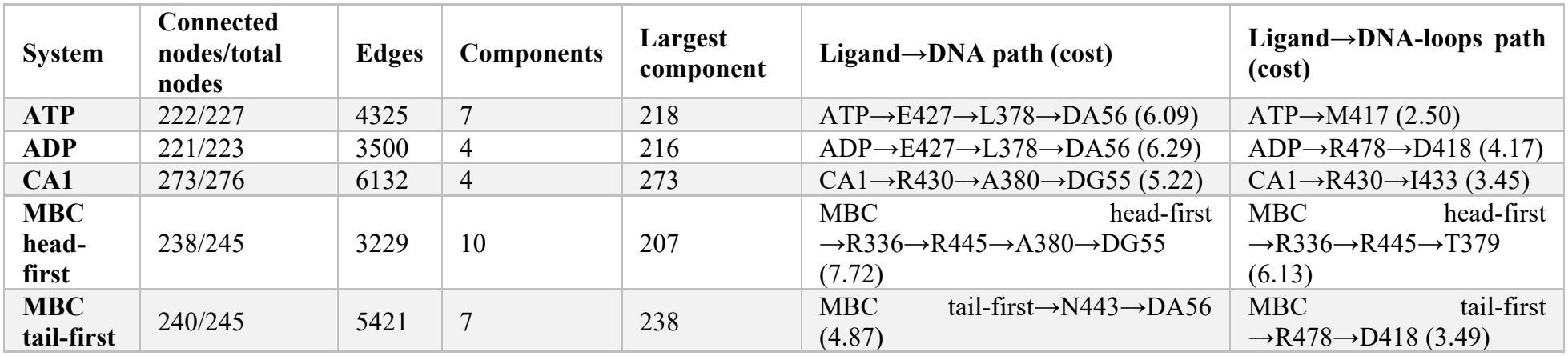
Positive correlation network. (threshold r ≥ 0.4).

| **System** | **Connected nodes/total nodes** | **Edges** | **Components** | **Largest component** | **Ligand→DNA path (cost)** | **Ligand→DNA-loops path (cost)** |
|---|---|---|---|---|---|---|
| **ATP** | 222/227 | 4325 | 7 | 218 | ATP→E427→L378→DA56 (6.09) | ATP→M417 (2.50) |
| **ADP** | 221/223 | 3500 | 4 | 216 | ADP→E427→L378→DA56 (6.29) | ADP→R478→D418 (4.17) |
| **CA1** | 273/276 | 6132 | 4 | 273 | CA1→R430→A380→DG55 (5.22) | CA1→R430→I433 (3.45) |
| **MBC head-first** | 238/245 | 3229 | 10 | 207 | MBC head-first →R336→R445→A380→DG55 (7.72) | MBC head-first →R336→R445→T379 (6.13) |
| **MBC tail-first** | 240/245 | 5421 | 7 | 238 | MBC tail-first→N443→DA56 (4.87) | MBC tail-first →R478→D418 (3.49) |

To assess whether each system’s shortest path also represented its network’s dominant communication route, rather than one route among several competing ones, we compared path residues against each network’s top 10 most central nodes, ranked by betweenness centrality (**Supplementary Table 1**). In ATP and ADP, path residues accounted for 3 of the top 10 hubs in each system, enforcing the main communication route in this network. This alignment dropped sharply in the inhibitor-bound systems: only 1 of 10 top hubs corresponded to a path residue in CA1 and MBC tail-first, and 2 of 10 in MBC head-first. In both CA1 and MBC head-first, the DNA terminus of the path (DG55) did not appear among the top 10 hubs at all, despite ranking first in ATP.

Cross-referencing each system’s reported communication path with direct contact frequency reveals a fundamental difference in how the ligand mediates these routes. In CA1, the dominant path runs through R430, contacted at 76% occupancy in CA1 and essentially 0% in every other system (ATP, ADP, MBC head-first, MBC tail-first), which is a direct, CA1-specific engagement, primarily steric rather than polar (H-bond frequency of only 3%). R430 appears in only two pairs of CA1 long-range correlation loss, indicating that its importance is specific to the network connectivity level of analysis. MBC head-first’s analogous path, by contrast, is mediated by residues the ligand does not contact: R336 and R445 show contact frequencies of 1% and 0%, respectively. This route is therefore mediated allosterically, with no direct-contact component, a plausible structural explanation for why MBC head-first’s overall network is smaller and more fragmented than CA1’s, despite occupying an overlapping region of the cleft. MBC tail-first’s path runs through N443, the residue defining MBC tail-first’s distinctive loop-bypassing route, which is itself uncontacted in MBC tail-first system.

### CA1, and to a lesser extent MBC head-first, establish an extensive anticorrelation network absent in ATP and ADP

We next explored whether these changes in positive coupling were accompanied by an organized network of opposing (anticorrelated) motion, applying the same approach with an edge threshold of r ≤ −0.12 (**Table 2**, **Figure 9**). In ATP, anticorrelated motion was minimal (28 edges, largest component of just 16 nodes), with no path linking the ligand to DNA, the cleft, or the DNA-contacting loops. ADP showed a similarly small, disorganized network. CA1, by contrast, produced a markedly different architecture: 1179 edges connected 207 nodes into a single dominant component, directly linking the ligand to DNA (→ DA63, cost 6.35) and to the DNA-contacting loops (→ S425, cost 2.92). The five most central residues in this network: K422, K600, S424, R635, A423 (**Supplementary Table 2**) coincide closely with the top hubs in the pairwise correlation loss, indicating that these residues have become part of a coordinated, oppositely phased motion involving the ligand itself. MBC head-first showed an intermediate network (426 edges, 131 nodes) with a weaker but still defined path connecting the ligand to both DNA (→ DG57, cost 4.80) and the loops (→ G428, cost 4.74). Its most central residue, G428, matches the same loop-region hub identified in the pairwise analysis for this system. MBC tail-first’s anticorrelation network was negligible by comparison (46 edges, no ligand to DNA path at all, and a maximum betweenness roughly 30-40-fold lower than for the equivalent hub residues in CA1 or MBC head-first).

**Figure 9.**
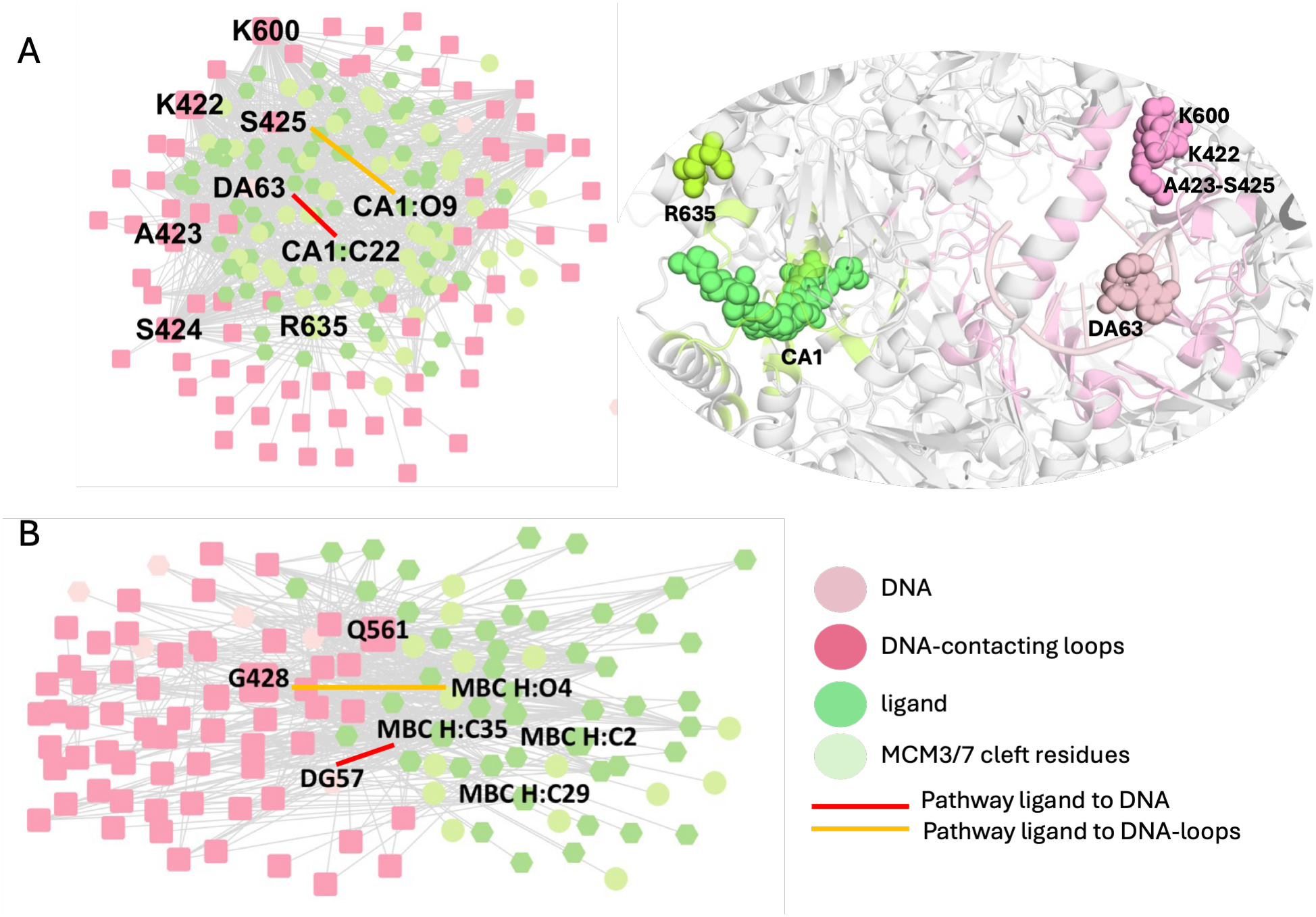
Anticorrelated network between ligand and DNA/DNA-contacting loops. Networks were constructed from each system’s mean dynamic cross-correlation matrix (DCCM), including all residue pairs with correlation ≤ −0.12. Nodes represent individual atoms, colored by structural class (ligand, MCM3/7 cleft, DNA-contacting loops, DNA); node size scales with betweenness centrality. The shortest path connecting the ligand to DNA and ligand to DNA-loops is highlighted (red and orange) for (**A**) CA1-bound, (**B**) MBC head-first bound. For the CA1-bound system, the path residues and the top 5 central residues (shown in spheres) are additionally mapped onto the corresponding structure.

**Table 2.** Anticorrelation network. (threshold r ≤ −0.12).

| **System** | **Connected nodes/total nodes** | **Edges** | **Components** | **Largest component** | **Ligand→DNA path** | **Ligand→DNA-loops path** |
|---|---|---|---|---|---|---|
| **ATP** | 24/227 | 28 | 208 | 16 | none | none |
| **ADP** | 71/223 | 122 | 154 | 67 | none | none |
| **CA1** | 207/276 | 1179 | 70 | 207 | CA1→DA63 (6.35) | CA1→S425 (2.92) |
| **MBC head-first** | 131/245 | 426 | 116 | 129 | MBC head-first →DG57 (4.80) | MBC head-first →G428 (4.74) |
| **MBC tail-first** | 48/245 | 46 | 203 | 19 | none | MBC tail-first →K422 (7.25) |

A further observation, though limited by the nature of single-atom analyses, concerns the ligand atoms defining each system’s anticorrelation path to DNA-contacting loops and DNA. In both CA1 and MBC head-first, the two systems with an organized anticorrelation network, the DNA loops-connecting path originates from a carbonyl oxygen on the coumarin scaffold (O9 in CA1, O4 in MBC head-first, **Figure 9**). In CA1, the corresponding DNA-connecting path atom (C22) belongs to the same buried coumarin ring system as O9 (lactone C), such that a single moiety anchors both connections, providing the strongest connected anticorrelation network overall. In MBC head-first, by contrast, the DNA-connecting path atom (C35) is a methyl carbon on the pyrrole substituent. Splitting the effect between two chemical moieties could plausibly contribute to decreased network connectivity in MBC head-first. In MBC tail-first, the corresponding path to DNA-loops originates from a carbon atom in the isopropyl tail, which occupies a similar spatial position as the coumarin ring in CA1 and the pyrrole in MBC-head-first, but instead produces a negligible anticorrelation network without any ligand to DNA path. This observation could facilitate a hypothesis for spatial dependency of a particular chemical character in the cleft to exert an inhibitory effect.

Multiple thresholds for both networks were evaluated for robustness in the CA1-bound system across a range of candidate cutoffs. The positive-correlation network’s ligand to DNA path was identical in cost and route at r ≥ 0.4 and r ≥ 0.5 and only fragmented, with more than double the cost, at the stricter r ≥ 0.6. Similarly, the anticorrelation network’s ligand-to-DNA and ligand-to-loop paths were identical at r ≤ −0.12 and r ≤ −0.15, with only node betweenness differing between them. Both thresholds therefore fall within a stable range rather than at the edge of network over-fragmentation (see Methods for full analysis).

## Discussion

This work examined the recently reported CMG helicase inhibitors Coumermycin A1 (CA1) and Methylbiocin (MBC). We characterized the structural and dynamic basis of their inhibitory activity, focusing on how each ligand influences the MCM3/7 cleft and the DNA-contacting loops that drive helicase motion. To gain insight into this process, we performed molecular dynamics simulations across whole 11-protein CMG helicase systems: apo, ATP-, ADP-, CA1-, and MBC-bound, with ligands occupying the MCM3/7 cleft. For MBC, we included two plausible docking-derived poses, head-first (CA1-like) and tail-first.

We started our analysis from local contacts formed by the ligands during the simulations. Contact frequency and hydrogen-bonding analysis within the MCM3/7 cleft showed that ATP and ADP remain tightly connected with the canonical nucleotide-binding regions: Sensor-2, the adenine-binding region, the arginine finger, Walker A, and α5. CA1 and MBC share most of these same regions, except the arginine finger, and both additionally contact the solvent-exposed region (W519–P525 in MCM7) and PS1 adjacent region (S333-I335 in MCM3). Some contacts are pose-dependent: Sensor-3 is contacted by CA1 and MBC head-first, but not by MBC tail-first. CA1 engages the broadest area of the cleft overall, forms the most extensive hydrogen-bond network, and is the only ligand to reach the PS1 region in MCM3.

We next asked whether this local engagement propagates outward, first to the intermediate DNA-contacting loops MCM3 and MCM7, located ∼10 Å away from the cleft, and then to long-range loops farther away (MCM4 and MCM6, ∼40Å). We addressed this using a pairwise Δ-correlation comparison to measure how each system’s dynamic coupling changes relative to ATP. This revealed a shared core of correlation loss common to ADP, CA1, and MBC head-first, present at both intermediate and long-range distances. The extent of this loss varies sharply across systems, which may reflect the distinction between ADP’s loss of activation effect and the inhibitors’ more targeted, disruptive action.

At intermediate range, ADP shows the largest effect of any system (85 pairs decreased by more than 0.2 relative to ATP vs. 27 and 14 pairs in CA1 and MBC head-first). The largest contributor, the solvent-exposed loop W519–P525 (engaged in up to 10 correlation-loss pairs), is not directly contacted by either ATP or ADP, indicating that this loss of correlation is not a direct consequence of reduced ligand contact but rather reflects a shift in the protein’s own dynamics upon nucleotide hydrolysis. Other substantially affected regions, such as Sensor-1 and Walker B, by contrast, are contacted by ATP but not ADP. Walker A and the arginine finger are contacted by both but less frequently by ADP, showing that a reduction in contact can also accompany correlation loss. Similar to ADP, CA1 and MBC head-first share intermediate loss in the solvent-exposed region (W519–P525 and α8) and in the arginine finger, but at a substantially smaller scale than ADP (2– 3 pairs versus up to 10). Because CA1 and MBC head-first directly contact the W519-P525 loop yet produce a smaller effect than ADP’s indirect one, the coupling loss in this region appears to be allosteric. CA1 additionally shows correlation loss in Walker A, Sensor-3, and PS1, similarly to ADP. Therefore, CA1, and to a lesser extent MBC head-first, appear to partially reproduce ADP’s baseline pattern of reduced activation, affecting the same intermediate loop residues, S373–G375 and M417–D418 in MCM3. MBC tail-first demonstrates a different pattern within the same intermediate region, where only 45 pairs weaken, while more than twice as many (106 pairs) strengthen instead, the opposite direction to ADP, CA1, and MBC head-first. This gain involves the same cleft regions as the loss observed elsewhere (Walker A, the solvent-exposed region, the adenine-binding pocket), indicating that identical contact regions can yield opposite dynamic outcomes depending on ligand pose.

Long-range correlations link the MCM3/7 cleft to the DNA-contacting loops of MCM4 and MCM6, which are ∼40 Å apart. ADP, CA1, and MBC head-first similarly show long-range loss to these regions, but to different degrees: CA1 the largest (218 pairs decrease by more than 0.2 relative to ATP), followed by MBC head-first (22 pairs) and ADP (16 pairs). All three systems lose correlation along the same core route: from the solvent-exposed (W519-P525) and α8 regions to the N580–S582 region of MCM4, and from PS1 to the S425–G428 region of MCM6: a region containing the invariant H2I serine. Notably, ADP reaches the same long-range regions with no direct contact in the solvent-exposed/α8 cleft part. This indicates that the solvent-exposed/α8 to MCM4 and MCM6 route is not created by ligand contact, and it could be an intrinsic feature of CMG’s dynamics that CA1, and to a lesser extent MBC head-first, amplify through direct engagement. This amplification seems to be proportional to direct ligand contacts since CA1 has higher contact occupancy at solvent-exposed and α8 regions. CA1 and MBC head-first additionally share loss of correlation from Sensor-2 to K600, the invariant PS1 lysine in MCM4, and from Sensor-3 to G428 in MCM6, which could reflect inhibitor-specific perturbation. The single largest decreases occur in CA1, at the R635–N580 and R635–S582 pairs. Beyond this shared core, CA1 alone engages a broader set of H2I residues in MCM6, including K422, A423, and E446, amplifying the long-range correlation loss effect. MBC tail-first again reverses the pattern: even though it directly contacts the same solvent-exposed (W519-P525) region, it produces a strong increase in long-range correlation directed to a different pair of loops, MCM2 and MCM5 (322 pairs). One MBC pose, head-first, partially reproduces CA1’s mechanism, whereas tail-first pose behaves in the opposite way, underscoring the importance of evaluating alternative binding modes.

A related pattern of shared contact but divergent downstream breadth is evident at Sensor-2 and Sensor-3. Sensor-2 and Sensor-3 are each contacted by CA1 and the MBC head-first, yet their downstream effects differ in extent. In CA1, Sensor-3 (E427) acts as a hub, driving loss at both intermediate and long-range. In MBC head-first, the same engagement shifts to the neighboring residue Q428 and produces only a single long-range pair, not the dual effect seen in CA1. Sensor-2 follows the same pattern: one pair of loss in MBC head-first, versus a broad effect across the motif in CA1. This suggests that a head-first-like pose is necessary to engage Sensor-2/Sensor-3 at all, but that CA1’s greater potency comes from the breadth of the resulting effect, not merely from contact itself.

Walker A exhibits extensive allosteric propagation. It is contacted by all three inhibitor-bound systems: most by CA1, least by MBC tail-first, making it a broadly shared contact rather than one specific to CA1. However, only CA1 builds an extensive correlation-loss network from it, reaching both H2I and PS1 residues in MCM4 and MCM6 loops. Within Walker A, both contacted residues (G384–A386, Q389) and uncontacted residues (G381, D382, K387) act as major hubs, each involved in up to 8 changed pairs, showing that engagement at one part of a motif can propagate to an untouched neighboring part of the same motif. In CA1, four Walker A residues also lose correlation at intermediate range, so this single motif contributes to both distance scales. MBC head-first, despite contacting Walker A just as persistently, builds no hub role there at all; its correlation-loss effect stays confined to the neighboring Sensor-2/Sensor-3 region. Hydrogen-bond strength at Walker A follows the same potency order: strongest in CA1, weaker in both MBC poses.

These findings were further supported at the network level. In ATP, the correlation network is organized around one dominant ligand-to-DNA route. Inhibitor binding shifts network centrality toward residues off this route, consistent with disruption of the ATP native pathway. CA1, and to a lesser extent MBC head-first, additionally establish an anticorrelation network that links the ligand directly to DNA, which is a distinct, oppositely phased dynamical effect absent in ATP and ADP. In CA1, the most central residues in this anticorrelation network (K422, K600, S424, R635, A423) are the same H2I/PS1 and cleft residues already identified as pairwise Δ-correlation hubs, which suggests that these residues are not simply losing coupling with the cleft but are entering a new, coordinated motion that directly involves the ligand.

Together, these results show that ligand occupancy of the MCM3/7 cleft shapes the DNA motor through a graded, distance-dependent effect. Correlation loss between the cleft residues and DNA-contacting regions demonstrated a similar core pattern in ADP-, CA1-, and MBC-bound systems. However, ADP correlation loss effect focused on intermediate regions, CA1 was largely long-range dominant, and MBC head-first fell in between. The strongest long-range effect, and the one most likely to destabilize the DNA motor, arises from the solvent-exposed pocket region and the α8 helix. R635, within α8, exhibits the largest single dynamic disruption among residues and is a central node in CA1’s anticorrelation network. This residue is not contacted by any of the ligands, suggesting the loss-of-correlation effect propagates through ligand-contacted residues in the solvent-exposed region and α8 helix. Closing the potency gap between MBC and CA1 may therefore require a targeted substituent that can frequently contact both the solvent-exposed regions and the α8 helix in a smaller, MBC-like scaffold. Other key regions, Walker A, Sensor-2, and Sensor-3, are already contacted by MBC head-first to a comparable degree to CA1; here, the limiting factor is not access but the breadth of the engagement, since CA1 affects entire motifs, while MBC head-first affects only isolated residues within them. Future analog design should therefore prioritize engaging these motifs broadly enough to affect multiple adjacent residues and introducing new chemistry specifically able to reach the α8 helix.

### Limitations

The analysis presented above identifies residues whose dynamic behavior is associated with inhibitors disruptive effects on cleft-to-DNA communication. These are correlational measures; they describe which residues move together, which residues lie on a shortest communication path, and which residues shift in their coupling to DNA, and none of them establish that a given residue is mechanistically required for the effect. Additionally, DCCM-based correlation reflects coupled atomic motion, not binding free energy or interaction strength; a residue can be dynamically central to the correlation network without contributing substantially to ligand binding, and conversely a strong direct contact doesn’t need to manifest as a prominent dynamic hub. Also, the relevance of the MBC head-first and tail-first poses used throughout this work is itself a modeling hypothesis rather than an experimentally confirmed binding mode.

## Methods

### Protein preparation

For all-atom computational studies, a complete model of the human CMG helicase was required. The cryo-EM structure PDB ID: 9E2Z [12] (resolution 2.6 Å) was selected as the starting model. We completed the missing regions in this structural model and deposited it in ModelArchive [20, 22] including the full modeling protocol. Following missing-loop reconstruction, the model was then subjected to additional preparation in Protein Preparation Wizard [23, 24] of the Schrödinger Suite to ensure correct protonation states of the newly built residues by PROPKA [25], followed by energy minimization in the OPLS4 force field [26] and manual inspection to remove steric clashes.

### Molecular docking

Molecular docking was performed using AutoDock Vina 1.5.7 [27] to generate possible binding conformations of CA1 and MBC (all in the RSRR configuration at the chiral sugar moiety) within the prepared CMG helicase model. Ligand structures were prepared using Avogadro 1.2.0 [28], where hydrogen atoms were added, and protonation states were assigned at pH 7.4. The ligands were subsequently energy-minimized using the MMFF94 force field [29], while preserving their stereochemistry. Protein and ligand structures were converted to PDBQT format using AutoDockTools 1.5.7 [21], with Kollman charges assigned to the protein residues to ensure compatibility with the AutoDock scoring function. Docking calculations were performed using a rigid receptor and flexible ligands. The docking grid was centered on the natively present ATP molecule located at the MCM3/7 interface. CA1 docking was performed using a 35 × 35 × 35 Å grid box search space. For MBC, an initial 25×25×25 Å grid was applied, which yielded the majority of tail-first poses for this compound, not CA1-like. To ensure adequate sampling of the alternative, head-first pose, a smaller supplementary grid (20×20×20 Å) was additionally used. For each ligand, 15 independent docking runs were performed. The top 100 ranked poses across all runs were collected and clustered based on heavy-atom RMSD using 2 Å, 3 Å, and 5 Å thresholds to identify distinct binding modes.

### Molecular dynamics simulations

To investigate the dynamics of the CMG helicase 11-protein complex, all-atom molecular dynamics (MD) simulations were performed. Multiple systems were constructed that differed in the composition of the MCM3/7 cleft, containing either ATP, ADP, CA1, MBC, or no ligand (apo state). All systems included DNA and Zn²⁺ ions, and a single-stranded DNA segment preceding the G-quadruplex. For nucleotide-containing systems, the Mg²⁺ ion and its associated hydration shell, present in the cryo-EM structure, were preserved. ADP molecule was generated by removing the terminal phosphate group from ATP. For systems containing CA1 or MBC in the MCM3/7 binding site, the Mg²⁺ ion and its hydration shell were removed. Ligand poses for CA1 and MBC were obtained from representative docking conformations. An additional apo system with an empty MCM3/7 cleft was also prepared.

System preparation was performed using the Protein Preparation Wizard in the Schrödinger Suite, following the procedure in the Protein Preparation section. N-terminal acetyl caps were added where appropriate, and truncated chains were capped with C-terminal methyl amide groups. Disulfide bonds and histidine protonation states were predicted within Schrödinger Suite. The proteins, DNA, and ATP/ADP were parameterized using the CHARMM36 force field [30], while CA1 and MBC ligands were parameterized using the CHARMM General Force Field (CGenFF) [31]. All simulations were conducted using GROMACS 2023.3 [32]. Each system was placed in a cubic simulation box extending at least 12 Å from the protein surface and was solvated using the CHARMM-modified TIP3P water model [30]. Systems were neutralized with Na⁺ ions, and a physiological concentration of 0.15 M NaCl was applied. Each system contained approximately 1.2 million atoms. Energy minimization was performed in three stages. First, steepest descent [33] minimization with positional restraints on heavy atoms of the protein, DNA, and ligands was carried out until the maximum force was below 1000 kJ·mol⁻¹·nm⁻¹. This was followed by an unrestrained steepest descent minimization to 500 kJ·mol⁻¹·nm⁻¹. Finally, conjugate gradient minimization [33] was applied until convergence to below 200 kJ·mol⁻¹·nm⁻¹. Following energy minimization, NVT equilibration was performed in the canonical ensemble at 300 K using the V-rescale thermostat [34]. Initial velocities were assigned from a Maxwell–Boltzmann distribution at 300 K. Positional restraints were applied to heavy atoms of the protein, DNA, and ligands to allow relaxation of solvent and ions. Separate temperature coupling groups were defined for (i) protein–DNA–ligand and (ii) solvent and ions. The NVT phase was carried out using a 2 fs time step, with all hydrogen-containing bonds constrained with the LINCS algorithm [35]. Short-range van der Waals interactions were treated using a force-switch function [36] with a cutoff of 1.2 nm. Electrostatic interactions were calculated using the Particle Mesh Ewald (PME) method [37] with a cutoff of 1.2 nm. Subsequently, NPT equilibration was performed at 300 K and 1 bar using the V-rescale thermostat and the C-rescale barostat [38]. Positional restraints were gradually released over five consecutive equilibration stages (total 20 ns). Production MD simulations were performed for 500 ns with a 2 fs time step. Coordinates and energies were saved every 10 ps. Each system was simulated in triplicate using independent initial velocity seeds.

### Molecular Dynamics Analyses

#### RMSD analysis and clustering

The backbone RMSD of the CMG complex was calculated in GROMACS, using the protein backbone atoms for both the least-squares superposition and the RMSD calculation, with the final equilibration frame as the reference structure. Ligand RMSD was calculated to assess ligand stability within the MCM3/7 cleft. To allow direct comparison across all systems, a common binding site definition was used: binding site residues were defined as any residue with an atom within 5 Å of either ATP or CA1 in their respective bound structures, combining both sets to capture the full extent of the cleft (ATP occupying the nucleotide-binding region, CA1 spanning the length of the tunnel). This definition yielded a binding site of 915 atoms, with residues listed in **Figure 3**. Trajectories were least-squares fitted using the backbone atoms of these binding site residues, after which RMSD was calculated on the ligand heavy atoms only, relative to the final equilibration frame. To extract representative ligand conformations, we performed trajectory clustering on the final 200 ns of each simulation using the GROMOS method [39]. The clustering was performed with multiple RMSD cutoffs ranging from ∼0.02 to 0.2 nm to find a reasonable distribution of frames. Representative structures from the top 3 clusters were extracted from each replica per system for visualization.

#### Ligand–MCM3/7 cleft contact frequency

Residue-level contact frequencies between each ligand and the MCM3/7 binding pocket (defined as above, 915 atoms) were calculated with MDAnalysis [40, 41] for the final 200 ns of the production run. For every trajectory frame, heavy-atom distances between the ligand and all pocket heavy atoms were computed, and a contact was recorded when the ligand–atom distance fell within 4.0 Å. Residue contact frequency was then expressed as the percentage of trajectory frames in which the residue remained in contact with the ligand. MCM3/7 cleft residues were classified into canonical AAA+ ATPase motifs: Walker A, Walker B, Sensor-1, Sensor-2, Sensor-3, the arginine finger, the PS1 loop, the adenine-binding pocket, and helices α5–α8 consistent with the literature definition [13].

#### Hydrogen bond analysis

Hydrogen bonds between each ligand and pocket residues were identified using the HydrogenBondAnalysis module of MDAnalysis for the final 200 ns of the production run, with a donor–acceptor distance cutoff of 3.5 Å and a donor–hydrogen–acceptor angle cutoff of 135°. For each pocket residue, hydrogen bond occupancy was calculated as the percentage of frames containing at least one hydrogen bond.

#### Pairwise protein–DNA contact frequency comparison across systems

Residue-level contact frequencies between the CMG complex and DNA were calculated for each system using the same approach as for ligand–pocket contacts. Protein residues considered were restricted to a common DNA-interface region, defined once from the ATP-bound system (the original cryo-EM structure) as all residues within 8 Å of DNA; this fixed residue set was then applied identically across all simulated systems. For the final 200 ns trajectory frames, heavy-atom distances between DNA and interface residue atoms were calculated using MDAnalysis, and a residue was scored as in contact when any of its heavy atoms fell within 4.0 Å of a DNA heavy atom. Residue contact frequency was expressed as the percentage of frames in which the contact was maintained.

To identify residues whose DNA-contact behavior changed in ligand-bound or apo systems relative to the ATP-bound reference, replicate-level residue contact frequencies were compared pairwise between each system and ATP. For each residue, the difference in contact frequency (Δ contact, %) was calculated between every replicate of the comparison system and every replicate of the ATP reference (3 × 3 = 9 pairwise differences per residue, for three replicates per system), yielding a distribution of pairwise differences per residue. Residues which showed a consistent change in DNA contact (both ≥ 7/9 pairwise differences shared the same sign and mean Δ contact ≥ 10 percentage points) were mapped onto the CMG structure (mean pairwise Δ contact value colored on a blue–white–red scale in PyMOL [42] onto the final simulation frame). For summary comparison across systems, the top 20 residues per system were combined into a heatmap, with residues annotated by their location within the H2I or PS1 structural elements [13].

#### Covariance and dynamic cross-correlation matrix (DCCM) calculation

Covariance matrices were calculated in GROMACS over the final 200 ns of each production trajectory, using protein Cα atoms as the least-squares fitting group to remove overall translation and rotation, and an analysis group comprising Cα atoms of MCM3/7 cleft residues, Cα atoms of DNA-contacting loop residues, DNA phosphorus atoms, and ligand heavy atoms. Cartesian covariance matrices were converted to atom-wise covariance and normalized to a dynamic cross-correlation matrix (DCCM) [43]. Three replicate DCCMs per system were averaged elementwise to obtain a mean DCCM per system, which was used for all subsequent analyses and figures. Analysis-group atoms were categorized into four structural classes: MCM3/7 cleft residues, DNA-contacting loop residues, DNA, and ligand, using the same residue definitions as in the contact and hydrogen-bond analyses. Mean DCCMs were visualized as heatmaps with analysis-group atoms grouped by structural class.

#### Structural mapping of dominant coupling sign

To summarize the character of long-range coupling for each analyzed residue, we defined, for each structural class, an allowed long-range partner class against which its correlations were evaluated (MCM3/7 cleft residues against DNA-contacting loops and vice versa; ligand atoms against DNA-contacting loops; DNA against MCM3/7 cleft residues). These assignments were applied identically across all systems. For each source atom, correlations from the mean DCCM to all atoms in the designated partner class were separated into positive and negative subsets. The cumulative strength of each subset (sum of positive values; sum of absolute negative values) was compared, and the subset with the greater cumulative strength determined the dominant coupling sign for that atom. The mapped value’s magnitude was then set to the single strongest correlation among partners sharing the dominant sign (maximum positive value if positive-dominated, most negative value if negative-dominated) and used for residue structural mapping on a blue–white–red scale in PyMOL onto the final simulation frame. This approach summarizes each residue’s net coupling tendency toward its partner class, reflecting whether its overall coupling behavior is predominantly positive or negative.

#### Pairwise DCCM comparison

To identify residue pairs whose coupling changed relative to the ATP-bound reference, replicate-averaged DCCM values of each comparison system were compared with those of ATP. Pairs were defined between each MCM3/7 cleft residue (source) and each DNA-contacting loop residue (partner), and the same Cα atoms were matched across systems by subunit, residue and atom identity. For each pair, the correlation difference was calculated from the unrounded correlations and rounded to two decimal places. Pairs with |Δ| ≥ 0.20 were retained as a fixed cutoff for a notable change. Retained pairs were separated by the sign of Δ: those with a lower signed correlation in the comparison system than in ATP and those with a higher signed correlation. Given that a substantial gain in correlation relative to ATP was observed only for the MBC tail-first system, gain-direction pairs were analyzed and reported specifically for that system, while all other systems were characterized by their loss-direction pairs.

#### Structural mapping of pairwise changes and bipartite networks

For each residue involved in at least one |Δ| ≥ 0.20 pairwise change, a representative Δ value was assigned as the single largest |Δ| among its partner pairs. This value was mapped in PyMOL for visualization, providing a residue-level structural summary of the most substantial pairwise coupling change involving that residue. Motif-annotated pairwise changes were represented as bipartite networks, with MCM3/7 cleft residues and DNA-contacting loop residues as nodes and |Δ| ≥ 0.20 pairwise correlation changes (Δ) as edges. Networks were prepared for visualization in Cytoscape [44].

#### Shortest path network analysis

Shortest path residue networks were constructed from each system’s mean DCCM using NetworkX (v3.6.1) [45] implemented in Python [46]. Two independent networks were presented per system using signed correlation values: a positive-correlation network, including all node pairs with r ≥ 0.4, and an anticorrelation network, including all node pairs with r < −0.12. The positive-correlation network threshold (r ≥ 0.4) was evaluated for robustness in the CA1-bound system by comparison with r ≥ 0.5 and r ≥ 0.6. The ligand-to-DNA path was identical in both cost and route at r ≥ 0.4 and r ≥ 0.5 (5.22), despite substantial edge loss and increased fragmentation (4 vs. 11 connected components), confirming that this path is insensitive to threshold choice within this range. At r ≥ 0.6, the network fragmented further (25 components) and the reported path more than doubled in cost (11.76), rerouting through a substantially longer chain of intermediate residues, indicating that this stricter threshold removes bridging edges necessary for a meaningful shortest-path result. On this basis, r ≥ 0.4 was retained as the threshold within the stable range rather than a value near the point of network over-fragmentation.

The anticorrelation threshold (r ≤ −0.12) was selected following a sensitivity analysis across a range of candidate cutoffs (r ≤ −0.01, −0.12, −0.15) in the CA1-bound system. At r ≤ −0.01, the network was fully connected (276/276 nodes, 7,775 edges) but excessively dense. At r ≤ −0.15, the network fragmented substantially (only 158/276 nodes were connected and 610 edges remained), losing much of its connectivity. The intermediate threshold of r ≤ −0.12 retained a single dominant component of 207 nodes (1,179 edges). It was sparse enough to exclude weak background correlations while preserving a coherent network backbone and was therefore used throughout.

In both networks, pairs of Cα atoms from adjacent residues of the same subunit were excluded to avoid trivial edges arising from immediate neighbors backbone connectivity. Edge weights were defined as the inverse of the absolute correlation value (1/|r|), such that more strongly correlated or anticorrelated node pairs were treated as more closely connected. For each network, the lowest-cost path between node classes (e.g., ligand to DNA, ligand to DNA-contacting loops) was identified using Dijkstra’s shortest-path algorithm [47], with total path cost calculated as the sum of edge distances along the route. Where a node class contained multiple atoms (e.g., ligand heavy atoms), the minimum-cost path across all source–target combinations within that class pairing was retained. Networks were prepared for visualization in Cytoscape.

## Data availability

https://github.com/Molecular-AI-Group/KatMizgalska/tree/CMG-helicase/MD_simulations

