## Supplementary Materials for "Allosteric Disruption of DNA-Contacting Loops in CMG Helicase Distinguishes a Potent Inhibitor from a Weaker Analog"

### Tables

**Supplementary Table 1**. Correlation network (threshold ≥ 0.4). Each network's top 10 most central nodes, ranked by betweenness centrality.

| **ATP-bound** | | | | |
|---|---|---|---|---|
| Rank | **Residue** | **Category** | **Betweenness** | **On path** |
| 1 | DA56 | DNA | 0.335 | ✓ |
| 2 | E427 | MCM 3/7 cleft residues | 0.314 | ✓ |
| 3 | DG58 | DNA | 0.293 | |
| 4 | L378 | DNA-loops | 0.272 | ✓ |
| 5 | DA60 | DNA | 0.177 | |
| 6 | G377 | DNA-loops | 0.082 | |
| 7 | K471 | DNA-loops | 0.061 | |
| 8 | A432 | DNA-loops | 0.057 | |
| 9 | A444 | MCM 3/7 cleft residues | 0.051 | |
| 10 | A472 | DNA-loops | 0.036 | |
| **ADP-bound** | | | | |
| Rank | **Residue** | **Category** | **Betweenness** | **On path** |
| 1 | E427 | MCM 3/7 cleft residues | 0.272 | ✓ |
| 2 | DG58 | DNA | 0.255 | |
| 3 | L378 | DNA-loops | 0.209 | ✓ |
| 4 | DA56 | DNA | 0.175 | ✓ |
| 5 | DA60 | DNA | 0.127 | |
| 6 | V433 | DNA-loops | 0.125 | |
| 7 | A444 | MCM 3/7 cleft residues | 0.115 | |
| 8 | G377 | DNA-loops | 0.102 | |
| 9 | T379 | DNA-loops | 0.088 | |
| 10 | DG57 | DNA | 0.075 | |
| **CA1-bound** | | | | |
| **Rank** | **Residue** | **Category** | **Betweenness** | **On path** |
| 1 | G377 | DNA-loops | 0.255 | |
| 2 | R430 | MCM 3/7 cleft residues | 0.197 | ✓ |
| 3 | DA56 | DNA | 0.190 | |
| 4 | A444 | MCM 3/7 cleft residues | 0.189 | |
| 5 | DC59 | DNA | 0.176 | |
| 6 | R616 | DNA | 0.139 | |
| 7 | DG58 | MCM 3/7 cleft residues | 0.136 | |
| 8 | CA1 atom C21 (coumarin moiety) | ligand | 0.095 | |
| 9 | V433 | DNA-loops | 0.093 | |
| 10 | V376 | DNA-loops | 0.071 | |

| **MBC head-first bound** | | | | |
|---|---|---|---|---|
| Rank | **Residue** | **Category** | **Betweenness** | **On path** |
| **1** | R336 | MCM 3/7 cleft residues | 0.157 | ✓ |
| **2** | A444 | MCM 3/7 cleft residues | 0.139 | |
| **3** | R445 | MCM 3/7 cleft residues | 0.109 | ✓ |
| **4** | L378 | DNA-loops | 0.101 | |
| **5** | MBC atom C2 (coumarin moiety) | ligand | 0.097 | |
| **6** | DG57 | DNA | 0.087 | |
| **7** | G377 | DNA-loops | 0.077 | |
| **8** | E427 | MCM 3/7 cleft residues | 0.066 | |
| **9** | R478 | MCM 3/7 cleft residues | 0.057 | |
| **10** | A615 | MCM 3/7 cleft residues | 0.050 | |
| **MBC tail-first bound** | | | | |
| Rank | **Residue** | **Category** | **Betweenness** | **On path** |
| **1** | S374 | DNA-loops | 0.205 | |
| **2** | A386 | MCM 3/7 cleft residues | 0.159 | |
| **3** | R478 | MCM 3/7 cleft residues | 0.128 | ✓ |
| **4** | DC59 | DNA | 0.081 | |
| **5** | DG58 | DNA | 0.075 | |
| **6** | S373 | DNA-loops | 0.072 | |
| **7** | DG57 | DNA | 0.064 | |
| **8** | Y559 | MCM 3/7 cleft residues | 0.061 | |
| **9** | A558 | MCM 3/7 cleft residues | 0.054 | |
| **10** | K471 | DNA-loops | 0.042 | |

**Supplementary Table 2**. Anticorrelation network (threshold of $r \leq -0.12$). Each network's top 10 most central nodes, ranked by betweenness centrality.

| **CA1-bound** | | | | |
|---|---|---|---|---|
| Rank | **Residue** | **Category** | **Betweenness** | **On path** |
| **1** | K422 | DNA-contacting DNA-loops | 0.148 | |
| **2** | K600 | DNA-contacting DNA-loops | 0.135 | |
| **3** | S424 | DNA-contacting DNA-loops | 0.104 | |
| **4** | R635 | MCM 3/7 cleft residues residues | 0.095 | |
| **5** | A423 | DNA-contacting DNA-loops | 0.05 | |
| **6** | DA63 | DNA | 0.041 | ✓ |
| **7** | S425 | DNA-contacting DNA-loops | 0.038 | ✓ |
| **8** | A426 | DNA-contacting DNA-loops | 0.033 | |
| **9** | CA1 atom O9<br>(coumarin moiety) | ligand | 0.03 | |
| **10** | V418 | DNA-contacting DNA-loops | 0.024 | |
| **MBC head-first bound** | | | | |
| Rank | **Residue** | **Category** | **Betweenness** | **On path** |
| **1** | G428 | DNA-contacting DNA-loops | 0.175 | ✓ |
| **2** | Q561 | DNA-contacting DNA-loops | 0.129 | |
| **3** | MBC atom C2<br>(coumarin) | ligand | 0.101 | |
| **4** | MBC atom C35<br>(methyl on the pyrrole) | ligand | 0.059 | |
| **5** | MBC atom C29<br>(isopropyl tail) | ligand | 0.042 | |
| **6** | MBC atom N2 (pyrrole) | ligand | 0.028 | |
| **7** | MBC atom C26<br>(isopropyl tail carbon linker) | ligand | 0.027 | |
| **8** | K422 | DNA-contacting DNA-loops | 0.026 | |
| **9** | G389 | DNA-contacting DNA-loops | 0.022 | |
| **10** | MBC atom C17<br>(sugar moiety) | ligand | 0.018 | |

### Figures

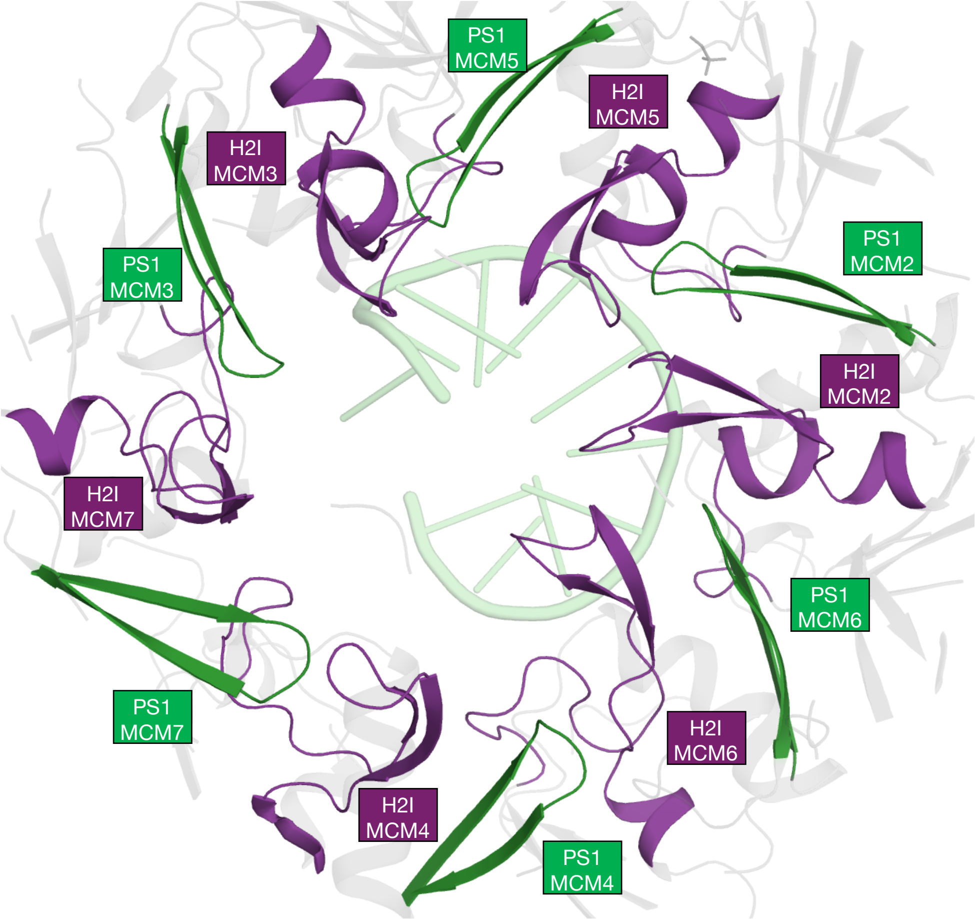


**Supplementary Figure 1**. DNA-contacting hairpin loops: the pre-sensor-1 (PS1) and the helix-2 insert (H2I) loop.

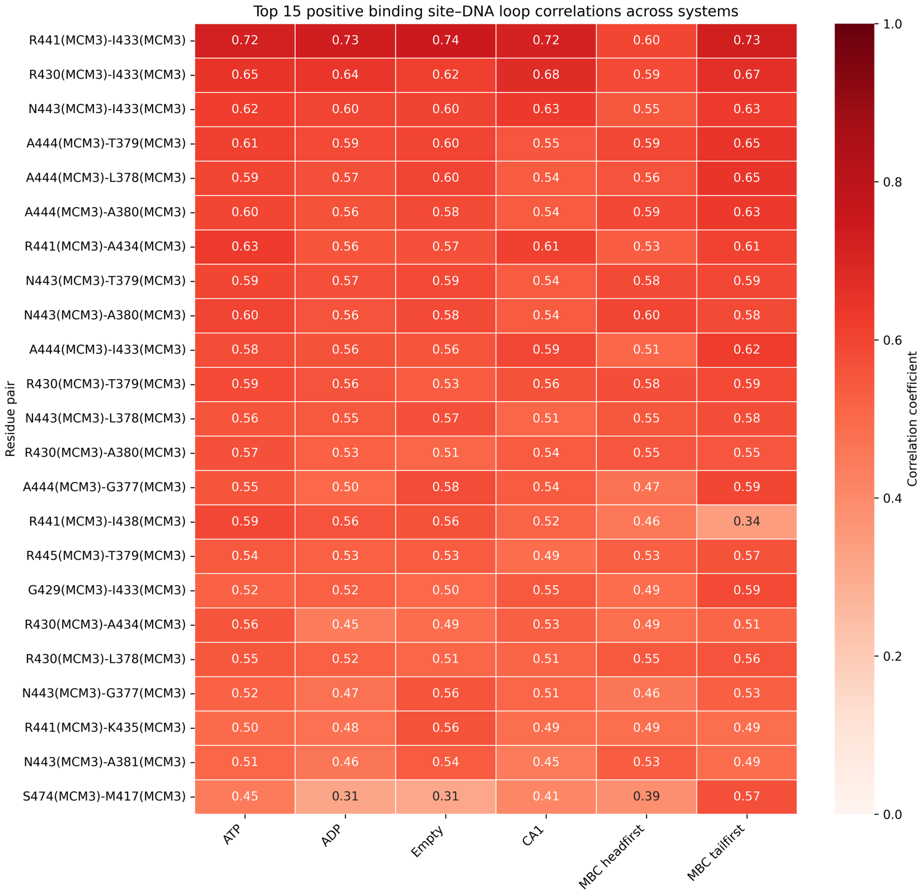


**Supplementary Figure 2:** The overlap of the highest correlation pairs across systems between the MCM3/7 cleft and DNA-contacting loops of the same subunits.

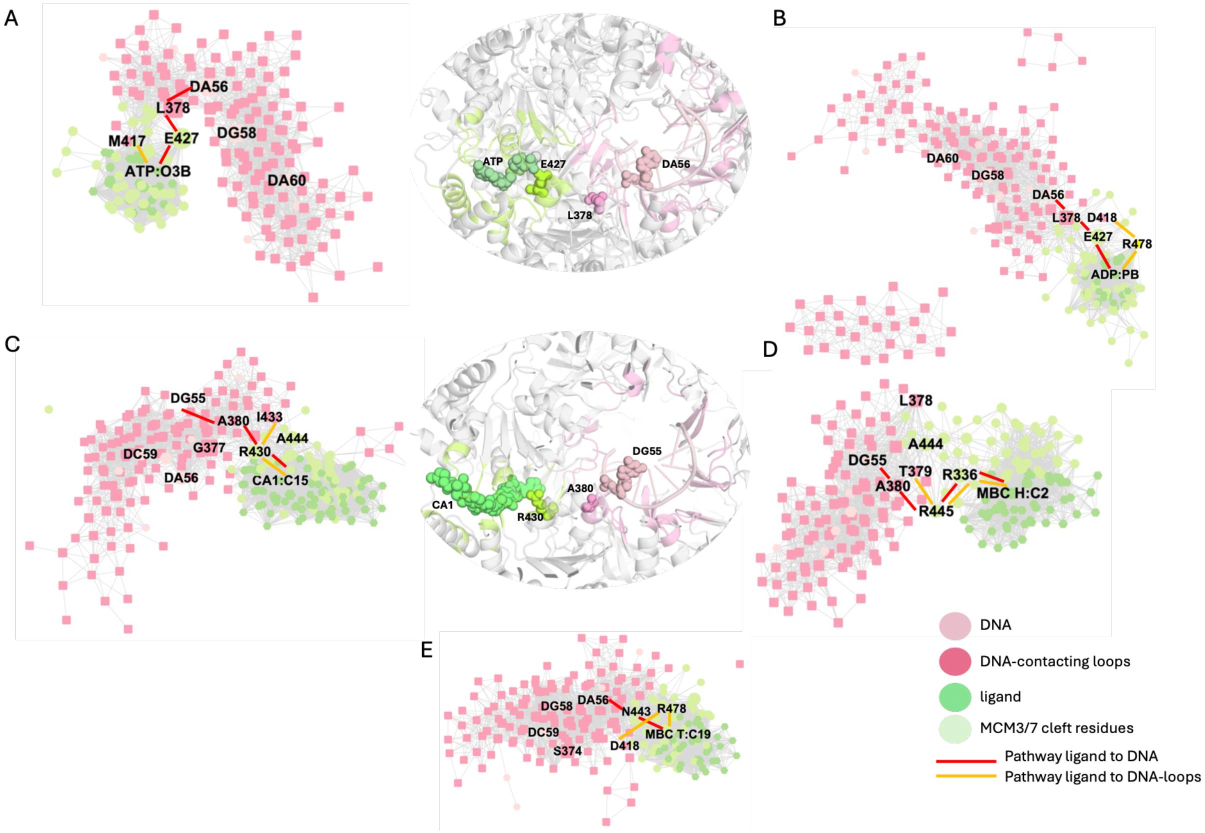


**Supplementary Figure 3. Long-range ligand-to-DNA communication pathways across nucleotide- and inhibitor-bound systems.** Networks were constructed from each system's mean dynamic cross-correlation matrix (DCCM), including all residue pairs with correlation $r \geq 0.4$ (sequence-adjacent pairs excluded). Nodes represent individual atoms, colored by structural class (ligand, MCM3/7 cleft, DNA-contacting loops, DNA); node size scales with betweenness centrality, such that larger nodes occupy more central positions within the network. The shortest path connecting the ligand to DNA and ligand to DNA-loops is highlighted (red and orange) for **(A)** ATP-bound, **(B)** ADP-bound, **(C)** CA1-bound, **(D)** MBC head-first-bound, and **(E)** MBC tail-first-bound systems. For ATP- and CA1-bound systems, the residues comprising the ligand-to-DNA path are additionally mapped onto the corresponding structure (PyMOL), shown as spheres.
